# A calibrated Cellular Potts Model identifies how rules governing division geometry and size-dependent growth impact *Drosophila* neuroblast lineage morphology

**DOI:** 10.64898/2026.12.22.776136

**Authors:** Sophia K. Jannetty, Danielle Vahdat, Mia Hoover, Clemens Cabernard, Neda Bagheri

## Abstract

*Drosophila* neural stem cells, or neuroblasts, divide asymmetrically to self-renew and produce differentiating progeny. The resulting lineages share a stereotyped morphology in which the neuroblast’s position always sits at the periphery. The cellular rules that give rise to this spatial organization are unknown. To identify which features of division and growth govern this distinct lineage morphology, we developed and interrogated a two-dimensional cellular Potts model of neuroblast lineages calibrated to experimental data. Simulations demonstrated how the neuroblast remained peripheral under moderate random reorientation of its polarity axis, broad division orientation ranges, and every cleavage-furrow position tested, but its position was internalized when its polarity axis turned persistently in one direction or when stem identity was assigned to a random daughter. We coupled furrow position to division orientation in the model to represent symmetrically dividing *mud* mutant NB lineages and found model-predicted mutant lineages outgrew experimentally measured mutant lineages. We imposed different growth regulatory regimes on the simulated mutant lineages and found that matching the experimentally measured *mud* mutant lineages required volume-responsive growth with birth-size-dependent division thresholds. With a reorienting polarity axis, mutant neuroblasts stayed clustered only with modest preferential adhesion to each other.

## Introduction

How cell-division events are regulated during development to consistently generate reproducible tissue-scale morphologies is a central question in developmental biology ^1,2^. The development of the cerebral cortex in the human brain relies on coordinated cell division events to generate the vast number of differentiated brain cells, while establishing complex cellular arrangements and organization. Neural progenitor cells (NPCs) constitute a key feature of the well-organized layered structure of the neocortex. Neurogenesis begins when NPCs switch from symmetric divisions, which expand the progenitor pool, to asymmetric divisions, which generate cellular diversity ^3–6^. Similarly, the stratification of the mammalian skin depends on the tight regulation of asymmetric cell division (ACD) ^6^. In ACD, a single parent cell produces daughters that differ in identity, size, or both. Each ACD can therefore determine the number of daughter cells, the daughter cell fates, the relative positions of the daughter cells, and the physical dimensions of the daughter cells, linking cell-scale division dynamics to the morphology of the resulting lineage ^7–11^. Correct regulation of ACD during development is therefore critical for achieving consistent tissue morphologies ^6,12,13^. Disruption of ACD regulation can alter tissue growth and organization and has been associated with abnormal brain development, neurodevelopmental disorders including microcephaly, and tumor formation ^12,14–17^. However, the features responsible for establishing and maintaining tissue morphogenesis and organogenesis through repeated asymmetric divisions remain incompletely understood.

*Drosophila* larval neural stem cells, called neuroblasts (NBs) provide a tractable system for studying the regulation of ACD orientation and geometry during brain development ^8,18^. NBs divide asymmetrically along their intrinsic apical-basal polarity axes to produce a larger apical daughter that retains NB identity, and a smaller basal daughter called a ganglion mother cell (GMC) (Fig. 1 A) ^18–20^. Each GMC divides once more to generate two terminally differentiated neurons or glia (Figure 1 A) ^18,19^. These successive divisions produce a consistent lineage morphology in which the NB remains at the outer (cortical) surface while GMCs and neurons form a cluster beneath it and neuronal axons project inward as a tract into the brain neuropile (Figure 1 C top) ^21^. This system therefore provides an opportunity to study how repeated cell-scale decisions about growth, division, and differentiation determine lineage-scale organization.

**Figure 1.**
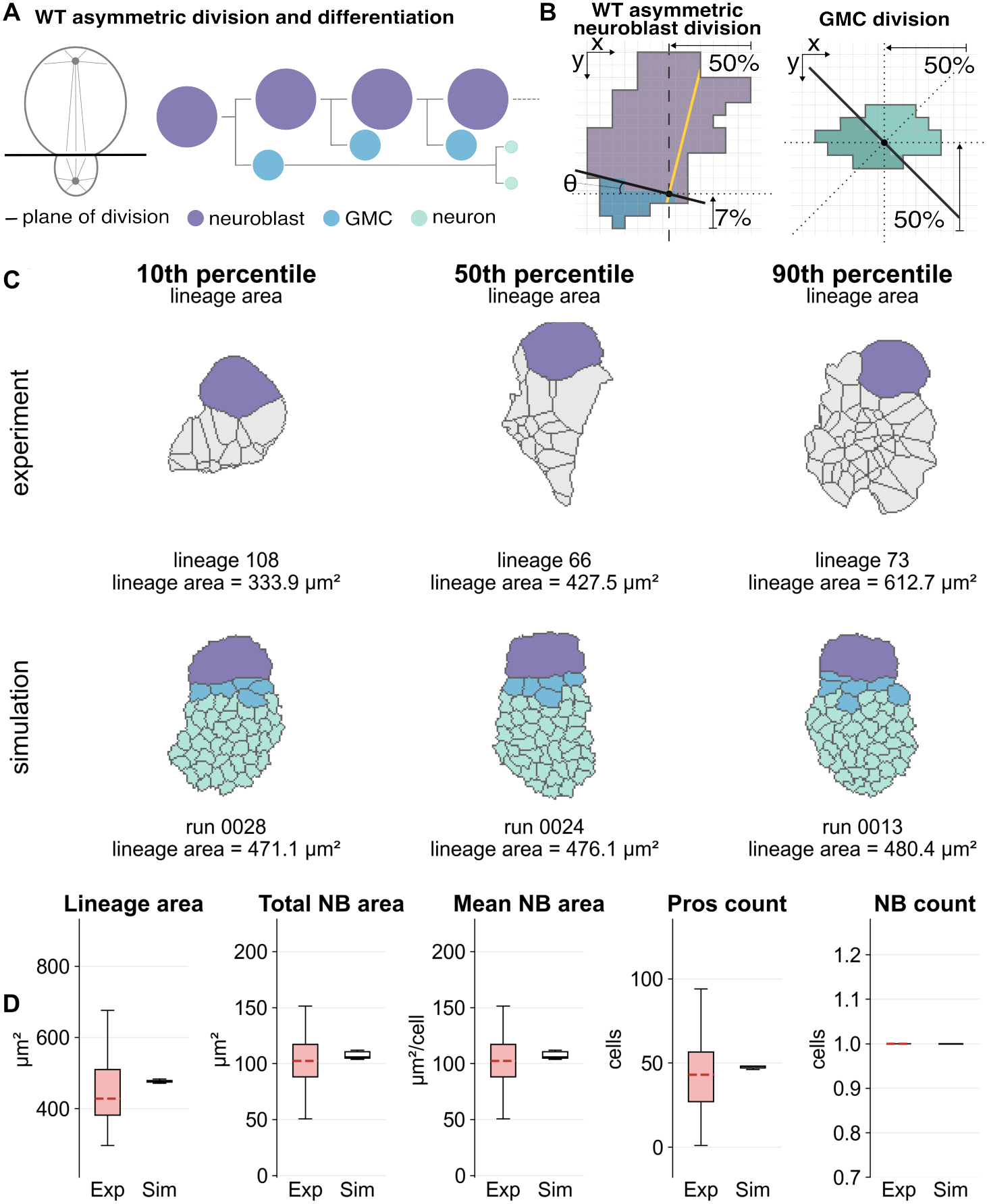
Calibrated CPM of the developing neuroblast lineage recapitulates expected WT lineage scale, composition, and organization. **A**. WT NB asymmetric division and differentiation. Left: the mitotic spindle is aligned with the apical–basal axis, and the division plane (black line) is displaced basally, so the NB divides into a large apical NB and a small basal GMC. Right: lineage tree; each NB division produces a new NB and a GMC, and each GMC divides once into two neurons. NBs are shown in violet, GMCs in blue and neurons in seafoam throughout. **B**. Implementation of these divisions in the CPM (gray grid, lattice sites; *x* and *y*, lattice axes). Left: WT NB division. The division axis (gold line) passes through the NB center along *x* (50%) and is tilted by an angle *θ* drawn from the WT division orientation range *N* (0°, 8°). The division plane (solid black line) is perpendicular to the division axis and is placed 93% of the way from the apical end of the cell along the apical–basal axis, so the basal GMC receives about 7% of the NB area. Right: GMC division. The division plane passes through the GMC center, splitting it into two equal neurons (50%/50%). **C**. Representative experimental (top) and simulated (bottom) WT lineages at the 10th, 50th, and 90th percentiles of lineage area within each dataset. Experimental lineages are 2D projections of segmented lineages, labeled by lineage ID, with the Dpn^+^ NB in violet and other cells in gray. Simulated lineages are labeled by run number. Areas are projected lineage areas. **D**. Distributions of the five calibration metrics for experimental (Exp, red) and simulated (Sim) WT lineages. Box plots show the median (dashed red line for experimental data) and interquartile range (IQR), with whiskers extending to the most extreme value within 1.5× IQR (*n* = 60 experimental lineages; *n* = 50 simulations).

Several distinct features of NB division act together to determine daughter cell orientation, size, and identity. Each NB establishes an apical-basal polarity axis at each cell cycle by localizing the Par complex (Bazooka/Par-3, Par-6, aPKC) to the apical NB cortex ^18,22–24^. The apical Par complex restricts the localization of the cell fate determinants Miranda (Mira), Numb (NUMB, NUMBL in vertebrates), Prospero (Pros; PROX1,2 in vertebrates), and Brain Tumor (Brat; TRIM3, in vertebrates) to the opposite basal cell cortex. ^18,22–24^. The apical Par complex is linked to the spindle orientation machinery, composed of the apically localized proteins Inscuteable (Insc; INSC in vertebrates), Partner of Inscuteable (Pins; LGN/AGS3 in vertebrates) and Galphai (Galphai1,2,3 in vertebrates). Pins connects to astral microtubules via the adaptor protein Mushroom body defect (Mud; NuMA in vertebrates), which is linked to the microtubule-motor protein Dynein ^6**?**^. This force generation machinery orients the mitotic spindle, ensuring that NBs divide along the apical-basal polarity axis. Correct spindle orientation therefore ensures that basal cell fate determinants segregate into the basal sibling cell, determining the identity of the daughter cells ^25,26^. In addition, spindle orientation also determines the NBs division orientation and the direction in which the daughters are positioned. Because spindle orientation is linked to the apical-basal axis in WT, the intergenerational maintenance of the apical-basal axis and the alignment of the mitotic spindle to that axis together determine where the daughters are positioned relative to each other.

A second key feature during NB ACD is the establishment of sibling cell size. The position or offset of the cleavage furrow along that apical-basal axis determines the daughter cells’ relative birth sizes. Because the cleavage furrow is shifted basally, each asymmetric division recreates a NB about twice the size of the differentiating GMC. In vivo cleavage furrow offset is determined by polarized actomyosin flow dynamics ^27–33^.

The combination of apical-axis orientation, spindle alignment, and cleavage-furrow offset determine where daughter cells are placed, how large they are at birth, and which identities they adopt. However, genetic redundancy, the intersection of molecular pathways, and lack of selective tools to perturb individual aspects of these mechanisms make it difficult to probe how cell polarity, spindle orientation and sibling cell size contribute to neurogenesis, lineage morphology and brain organization.

Here, we develop an agent-based model to dissect these individual processes in silico. Agent-based models (ABMs) represent individual cells as interacting entities with explicit spatial representations and rules for growth, division, differentiation, and neighbor-dependent behavior. Thus, ABMs enable the modeling and analysis of how cell behaviors are influenced by internal and external factors. For a spatial representation, cellular Potts models (CPMs) are effective at capturing cell shape, cell division, cell-cell adhesion, and intercellular interactions, allowing lineage morphology to emerge from local cell-scale interactions ^34–37^. These capabilities make CPM-based ABMs particularly useful for cell/organism developmental questions in which tissue morphology is an output of interest. CPM-based ABMs enable *in silico* interrogation of how neurogenesis progresses after imposing perturbations that are difficult or impossible to execute and observe *in vivo*.

We develop and calibrate a two-dimensional CPM-based ABM of developing *Drosophila* NB lineages. We show that the peripheral position of the WT NB tolerates moderate random variation of the apical–basal axis between divisions, and that such variation is needed to match experimentally measured NB positioning, but that the NB is internalized when the axis turns persistently in one direction. We further show that a peripheral NB requires NB identity to be assigned consistently to the daughter at the same pole, whether apical or basal, and is comparatively insensitive to the range of division orientations and to the position of the cleavage furrow. We next modeled *mud* mutant lineages by coupling the division offset to division orientation with a logistic function, which yields asymmetric divisions in WT and a *mud*-like rate of symmetric divisions from the measured division orientation ranges of the two genotypes. Under WT growth rules, simulated *mud* mutant lineages were much larger than experimentally measured lineages; experimentally consistent mutant growth required volume-responsive growth regulation coupled to birth-size-dependent division thresholds. Finally, we examined how variation of the apical axis between divisions and preferential NB–NB adhesion influence the clustering of supernumerary NBs and found that preferential NB–NB adhesion maintains NB clustering despite apical-axis reorientation.

## Results

### CPM-based ABM recapitulates asymmetric cell division of Drosophila neural stem cells *in silico*

We developed and calibrated a spatiotemporal two-dimensional CPM-based ABM, recapitulating the Drosophila type I NB lineage. Type I NBs (NBs, hereafter) divide asymmetrically, yielding a larger NB daughter and a smaller Ganglion Mother Cell (GMC) daughter. In type I lineages, these GMCs divide once more into two neurons or glia ^20^. In our model, we implemented type I NB lineage behavior with three cell types that have distinct growth and division dynamics: NBs, GMCs, and neurons. In our base model implementation, wild type (WT) NBs divide asymmetrically, producing a larger apical daughter that remains a NB and a smaller basal daughter that becomes a GMC. GMCs then divide once more symmetrically to produce two neurons. Neurons neither grow nor divide (Fig. 1B, right). Each model was initialized with one NB centered in the simulation space and ran for 36 hours of simulation time.

To simulate WT asymmetric NB division, we assigned each NB an intrinsic apical axis (Fig. 1B, left, dashed line). To enable asymmetric division that yields a large apical cell and a smaller basal cell, we added a cleavage-furrow offset parameter that specifies how far the cleavage furrow should be displaced towards the basal end of the cell (Fig. 1B, left, dotted line, see STAR Methods for details on cleavage-furrow offset parameter calibration). At each division, the division axis is oriented around the apical axis by an angle drawn from the WT division orientation range, *N* (0°, 8°) ^26^ (Fig. 1B, left, gold arrow). This distribution was parameterized such that approximately 94% of the division axes drawn from the distribution lie within 15° of the polarity axis in WT NBs, aligning with the reported measurements in Siller et al. 2006^26^.

After division, NBs lose some of their mass to the GMC daughter. In the developing larval brain, NBs regain the lost volume before dividing again ^20,38^. In the CPM-based ABM, we implemented this observation as follows: NBs and GMCs grow until they reach a division threshold defined by their size immediately following division multiplied by a size-target parameter. For NBs, the size-target parameter is set so that post-division NBs are the same volume as the first NB in the simulation. For GMCs, the size-target parameter is set so the neurons and GMCs together sum to an experimentally accurate volume. For NBs, the model additionally enforces a minimum viable initial (or critical) volume; this floor reflects our expectation that NBs have a minimum viable volume. This floor is set to 20% of the calibrated WT NB critical volume (see STAR Methods), which is about 50% the volume of the smallest WT NB volume in our dataset.

We used experimental WT lineage data ^39^ to define the target metrics for the 36-hour simulation window. Our reference dataset consisted of immunohistochemistry-stained WT larval brains collected 72–96 hours after egg laying, which corresponds to the end of the developmental period represented in the model. These samples were stained for the nuclear NB marker Deadpan (Dpn), the nuclear differentiation marker Prospero (Pros), which marks GMCs and neurons ^40,41^, allowing us to identify NB and non-NB nuclei within each lineage. From this dataset, we segmented Dpn+ NBs, Pros+ GMCs and neurons, and the lineage as a whole using an additional cytoskeletal marker. WT lineages contained a mean of 44.93 ± 21.86 Pros^+^ cells and exactly one Dpn^+^ NB. To enable direct comparison with the 2D simulations, we projected each segmented lineage onto a 2D plane and extracted five endpoint summary metrics for calibration: lineage area, Pros^+^ cell count, Dpn^+^ cell count, total Dpn area, and mean Dpn area (see STAR Methods). WT lineage area averaged 452.41 ± 105.90 *µ*m^2^, and because WT lineages end with one NB, total and mean NB area were both 104.29 ± 38.04 *µ*m^2^. In experimentally measured developing WT brains, the cell cycle is variable but ranges between 45-180 minutes. GMCs take longer than 8 hours to divide ^19,38,42,43^.

We next calibrated the growth rate and division thresholds for NBs and GMCs in our simulation so that our simulations would reach our experimentally derived lineage areas, Pros+ cell numbers, and cell cycle duration targets ^39^. First we simultaneously calibrated the NB growth rate, the NB size target, and the offset of the NB division-plane while requiring GMCs to double in size before dividing. These NB parameters were calibrated jointly through iterative rounds of parameter sweeps and simulation until simulated NB area, NB cell-cycle duration, and Pros^+^ cell count each fell within the experimental distribution. The final calibration placed the NB division plane offset at 93% of the cell’s length along its apical-basal axis from the apical end of the cell (Fig. 1B, left, dotted line) and set the NB size target to 1.075, meaning an NB grows to be 1.075x its initial post-division area before dividing. After calibration of the NB parameters, simulated lineage area remained above the experimental range. We therefore calibrated the GMC size target and growth rate jointly using lineage area as the target metric. The final calibration set the GMC size target to 1.4, meaning the GMC divides once it reaches 1.4× its birth size (Table 1; see for full parameter values and the calibration workflow).

**Table 1.**
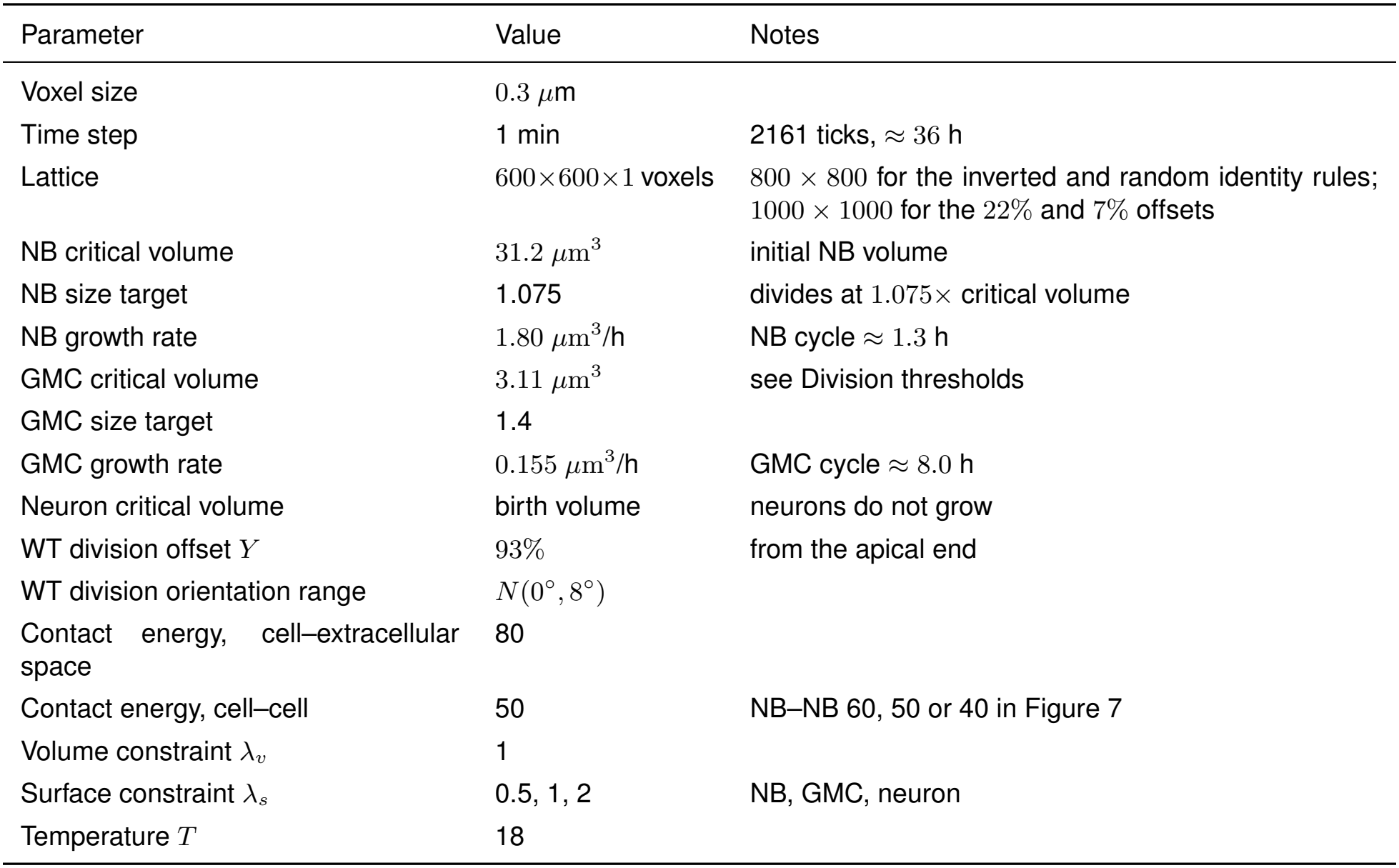
Core parameters of the calibrated WT model.

Across simulated WT runs, the model produces lineages with a mean area of 476.1 *µ*m^2^, 47.4 Pros^+^ cells, one Dpn^+^ neuroblast, and a mean neuroblast area of 107.3 *µ*m^2^, all within the interquartile range and within one standard deviation of the mean of the experimental WT lineages (Fig. 1D, Fig. S1). The distribution of cells in the simulated baseline lineages resembled experimental WT lineages (Fig. 1C). Together, these results indicate that the calibrated WT CPM captures the expected scale and cell-type composition of the lineage.

### Reorientation of the apical axis between divisions impacts NB exposure at the lineage surface

In WT *Drosophila* larval brains, NBs reside at the outer (cortical) surface of their lineage, with the lineage’s neuronal cell bodies forming a cluster beneath it and their axons projecting inward as a tract into the neuropile ^21^. This lineage organization is stereotypic and the underlying regulatory mechanisms that establish it are unknown. We therefore used our ABM to explore which features of asymmetric division establish and maintain the peripheral NB position and lineage morphology.

WT NBs are intrinsically polarized, with a molecularly defined apical–basal polarity axis established by polarity proteins that localize asymmetrically to the apical and basal cell cortex ^23,24^. The mitotic spindle is aligned with this axis through Pins/Mud-dependent capture of astral microtubules at the apical cortex ^19,26,44,45^, so that NBs divide along the apical–basal axis and place each newly formed GMC basally, opposite the apical NB pole. The polarity axis is re-established *de novo* at each division rather than inherited from the previous one ^19,23^.

We modeled two sources of variation at each NB division. First, the NB’s apical axis is reoriented by an angle drawn from a normal distribution with mean 0°. Second, the division axis is oriented around the apical axis by an angle drawn from the WT division orientation range, *N* (0°, 8°), following the distribution of spindle orientation angles measured in Siller et al. 2006 (Fig. 2C, left) ^26^. In the baseline model, the apical axis is not reoriented.

**Figure 2.**
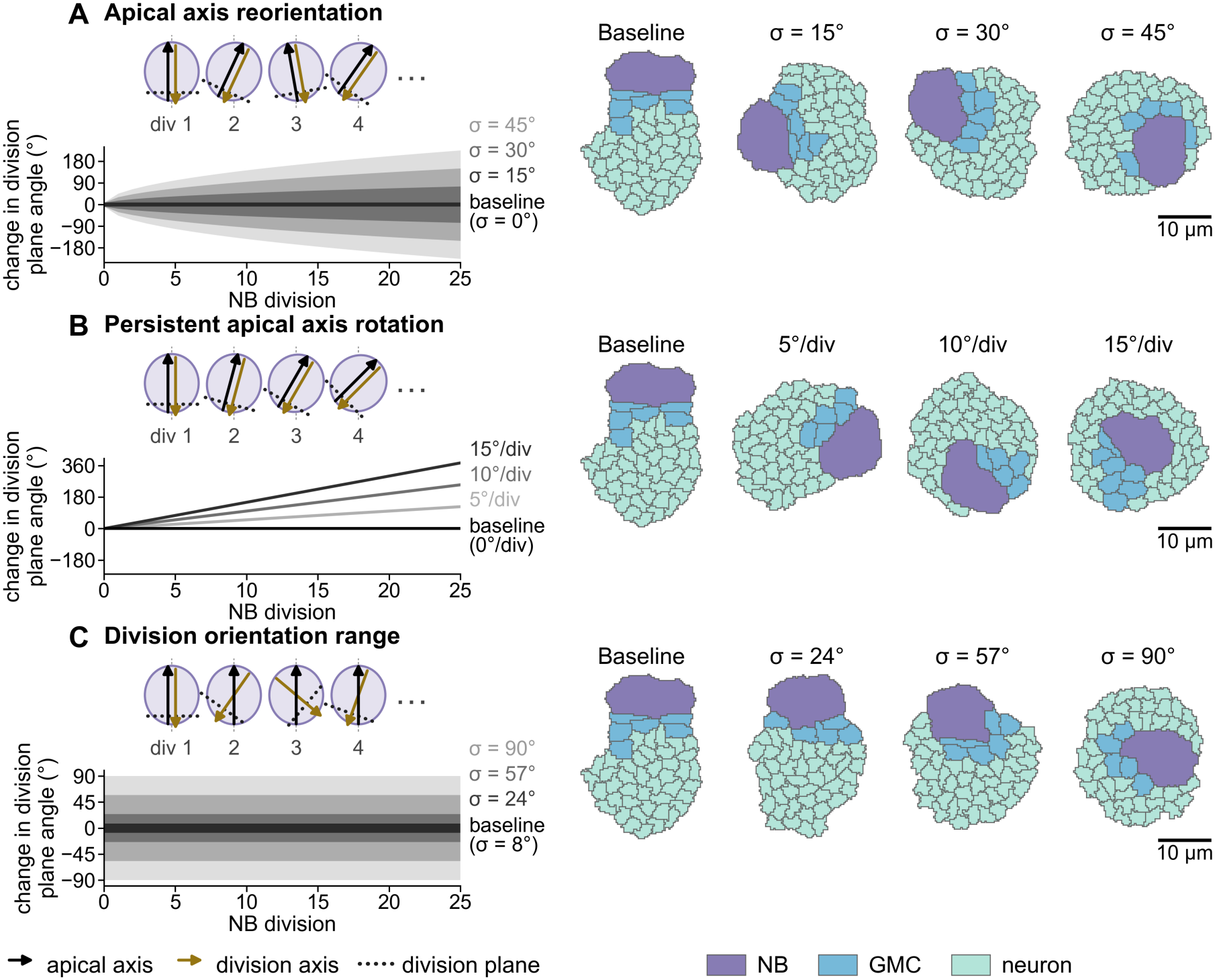
Peripheral NB morphology requires a stable apical axis between generations. Each row shows one perturbation of how the NB orients its divisions. Left: cartoons of four successive NB divisions (illustrative angles; the ellipsis indicates that divisions continue), drawn with the apical axis (black arrow), division axis (gold arrow), and division plane (dotted line). Below the cartoons, graphs show the expected change in division-plane angle over 25 NB divisions for each condition. Right: representative lineages at the end of the simulation for each condition, colored by cell type (NB, GMC, neuron) and shown at the same scale. Each example is the run closest to its condition’s median NB exposure. NB exposure for every condition is quantified in Fig. 4 (*n* = 50 simulations per condition). **A**. Apical-axis reorientation. At each division the apical axis is rotated by an angle drawn from *N* (0°, *σ*). These rotations accumulate as a random walk, so the spread of the division-plane angle grows with division number (shaded band, ±1 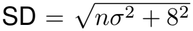 after *n* divisions). The baseline (*σ* = 0°) has no reorientation. **B**. Persistent apical-axis rotation. At each division the apical axis is rotated by the same angle in the same direction, so the mean division-plane angle increases linearly with division number (line, *n*× the per-division rotation). The baseline (0°/div) has no rotation. **C**. Division orientation range. The apical axis stays fixed, and the division-plane rotation is drawn independently at each division from *N* (0°, *σ*). Because each division resets to the apical axis, the spread does not accumulate (shaded band, ± *σ*). The baseline is the WT range (*σ* = 8°). Scale bars: 10 *µ*m.

We asked how the consistency of the apical axis between generations impacts the morphology of the WT NB lineage. To increase apical axis variation, we raised the standard deviation of apical-axis reorientation distribution from 0° (baseline) to 15°, 30°, and 45°. Drawing rotations from these distributions yielded average apical-axis reorientations of approximately 12°, 24°, and 36° per division in either direction. In all of these simulations, the division orientation range distribution was held constant at the experimentally parameterized *N* (0°, 8°). For each condition, we ran 50 simulations and quantified location of the NB in the lineage by measuring the fraction of the NB perimeter exposed to extracellular space.

Without reorientation, NBs were more exposed than in experimental WT lineages (median 0.66 vs. 0.40; Fig. 4, Fig. 2A right). Increasing the reorientation range lowered NB exposure progressively (Fig. 4, apical-axis reorientation). At 30° the NB exposure was 0.41, which matched the experimental WT median. At 45°, the NB was largely internalized (median exposure 0.18). We conclude that a moderate random variation of the polarity axis between divisions reproduces the WT position of the NB at the lineage surface; too little variation leaves the NB overly exposed, and too much variation places it within the lineage. This analysis suggests that WT NB lineage morphology depends on a moderate degree of apical axis variation between divisions.

### Persistent directional turning of the apical axis yields an internalized NB

In Fig. 2A, the apical axis reorients in a random direction at each division, so successive changes tend to cancel and the apical axis drifts only slowly away from its original orientation. We asked how the lineage would respond if the apical axis turned consistently in one direction after each division. At each division, we rotated the apical axis by the same angle in the same direction (standard deviation 0°), so that the axis turns steadily across successive NB divisions. As before, we oriented the division axis around the current apical axis using the WT division orientation range, *N* (0°, 8°) (Fig. 2B, left). We tested turns of 5°, 10°, and 15° per division and compared them with the baseline lacking apical axis reorientation. We ran 50 simulations per condition. Even small persistent turns displaced the NB from the lineage surface (Figs. 2B and 4). NB exposure fell from 0.66 without reorientation to 0.54 at 5° and 0.19 at 10° per division, and collapsed completely at 15° (median 0.00).

The persistence of the rotation direction, rather than the size of each rotation, drove NB internalization. A persistent turn of 10° per division was smaller than the average 12° we saw when applying apical axis reorientation with a standard deviation of 15°, yet it lowered NB exposure to 0.19 compared with 0.57 (Figs. 2A, 2B, 4). Likewise, a persistent 15° turn enclosed the normally peripheral NB. Notably, this per-division rotation is smaller than the average rotation under random reorientation with *N* (0°, 30°), which has a mean magnitude of 24°, yet that condition preserved WT-like exposure. We therefore conclude that within the model, the WT peripheral NB organization tolerates substantial random variation of the polarity axis between divisions, but not a consistent turn in one direction.

### Increasing division orientation range has limited effects until it reaches extreme values

Next, we modeled how loosening the coupling between mitotic spindle and the apical–basal polarity axis affects NB position and lineage morphology. We held the apical–basal axis fixed between NB divisions, as in the baseline model, and instead varied the division orientation range. This range is the distribution that sets how far the division axis is allowed to rotate in relation to the apical axis. In the baseline, the distribution was centered at 0°, with a standard deviation of 8°, matching the measured alignment of WT spindles with the polarity axis ^26^ (Fig. 1B, left, solid line; Fig. 2C).

We asked whether increasing this stochastic variation around a stable apical axis was sufficient to disrupt the peripheral NB phenotype. We increased the standard deviation of the division orientation range from the WT value of 8° to 24°, 41°, 57°, 74°, and 90°, evenly spaced up to 90° (Fig. 2C, 4). Here, successive divisions fluctuate around the same apical–basal orientation and do not drift away from it.

Moderate increases in the division orientation range had only modest effects on the peripheral NB phenotype (Fig. 2C). NB exposure to extracellular space declined gradually with increasing range, from 0.66 at 8° to 0.60 at 24°, 0.56 at 41°, and 0.43 at 57°, close to the experimental WT median (Fig. 4), and these lineages retained a peripheral NB. Thus, the lineage tolerated substantial stochastic variation of the division orientation around a stable axis while preserving the peripheral NB phenotype.

At the largest ranges tested (74° and 90°), this tolerance broke down: NB exposure fell to 0.22 and 0.09 below the experimental range as large rotations of the division plane placed progeny around the NB (Fig. 2C, 4). These results indicate that variability in division orientation disrupts lineage organization only when it becomes very large. Together with Fig. 2A and B, they suggest that preserving a consistent apical–basal orientation across divisions is more important for the peripheral NB organization than tightly limiting the scatter of each division around that orientation.

### Peripheral NB morphology requires fate–positioning coupling where the model assigns NB identity to the daughter cell at one pole

In *in vivo* WT NBs, the apical daughter cell retains the NB identity following asymmetric division. Mechanistically, this retention is due to the basal segregation of cell fate determinants. For instance, in WT NBs, the transcriptional repressor Pros is consistently inherited by the smaller basally formed GMC, inducing the expression of cell differentiation genes and inhibiting the expression of neural stem cell genes ^46^. In our model, we implement this inheritance by assigning NB identity to the daughter positioned more apically along the cell’s apical axis.

To test whether the consistent assignment of NB identity to the apical daughter is responsible for the peripheral NB phenotype, we implemented three differentiation rulesets that vary inherited NB daughter identity at each division (Fig. 3 A, see STAR Methods). In the basal GMC WT ruleset, the apical daughter remains a NB and the basal daughter becomes a GMC. In the inverted apical GMC ruleset, the apical daughter becomes a GMC and the basal daughter remains a NB. In the random GMC ruleset, GMC identity is assigned to one of the two daughters at random per division. We ran all three conditions at a 50% division-plane offset to keep daughter-cell size relationship consistent across conditions. At any other offset, switching which daughter differentiated would produce different initial size asymmetries between the NB and GMC (see STAR Methods). We recalibrated the NB and GMC growth rates so that the time between successive divisions of each cell type stayed the same across offsets. All other parameters were held at their WT-baseline values.

**Figure 3.**
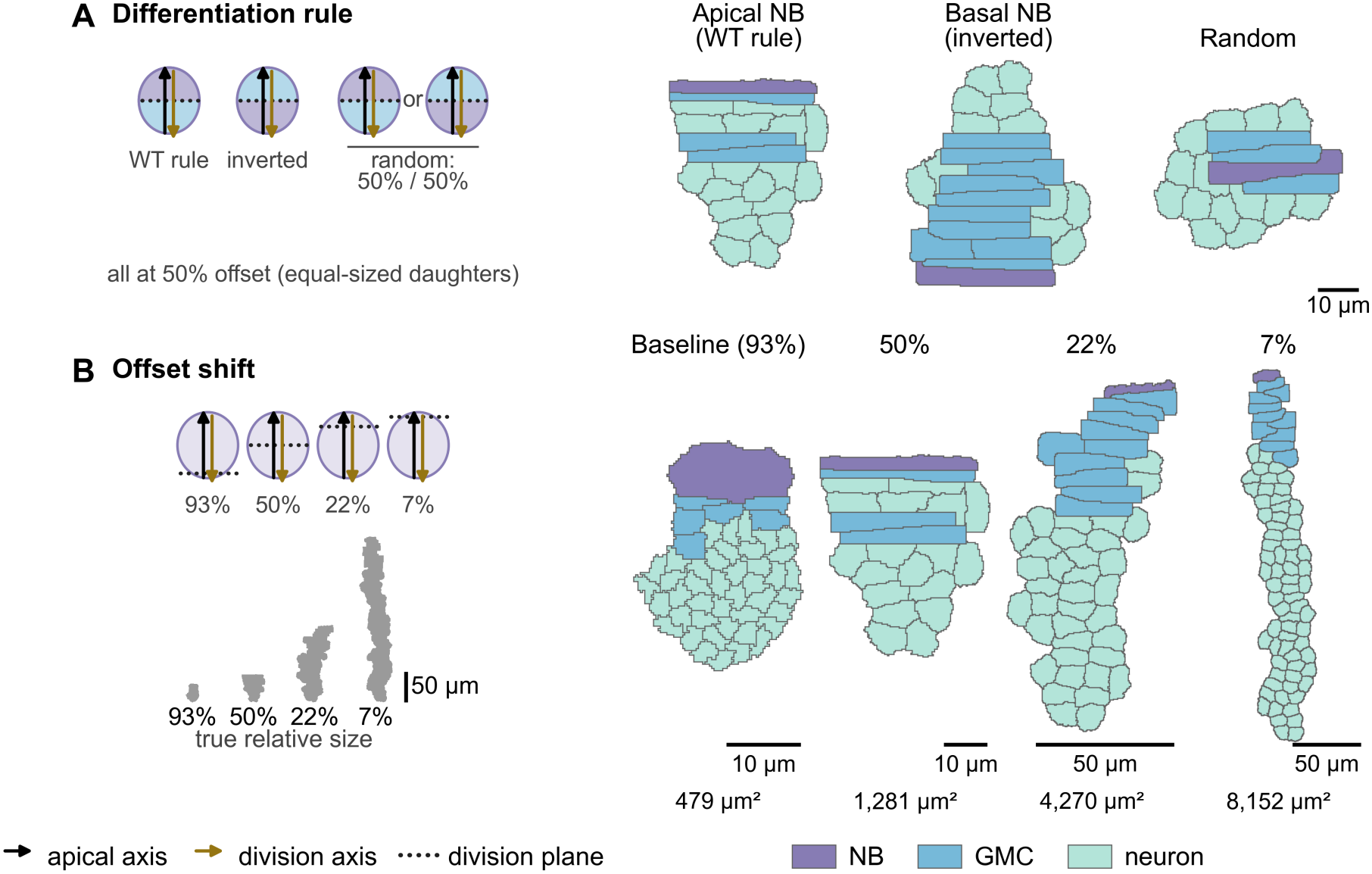
Peripheral NB morphology requires assigning NB identity consistently to one pole, but not a particular division offset. Each row shows one perturbation of NB division, drawn with the symbols used in Fig. 2. Left: cartoons of the division rule for each condition. Right: representative lineages at the end of the simulation, colored by cell type (NB, GMC, neuron). NB exposure for every condition is quantified in Fig. 4 (*n* = 50 simulations per condition). Each example is the run closest to its condition’s median NB exposure. **A**. Differentiation rule. All conditions use a 50% offset, so both daughters are the same size. Cartoon halves are shaded by the identity each daughter takes. The NB identity is assigned to the apical daughter (WT rule), to the basal daughter (inverted), or to either daughter with probability 0.5 at each division (random). Lineages are shown at the same scale. **B**. Division offset. The division plane is placed at the indicated fraction of the NB length from the apical edge (WT baseline, 93%), which sets the relative sizes of the two daughters. NB and GMC growth rates were set for each offset (Table 2; STAR Methods). Because lineage size differs greatly between offsets, each lineage is scaled to fit its box (see scale bars and areas); gray silhouettes show the same lineages at their true relative size.

**Figure 4.**
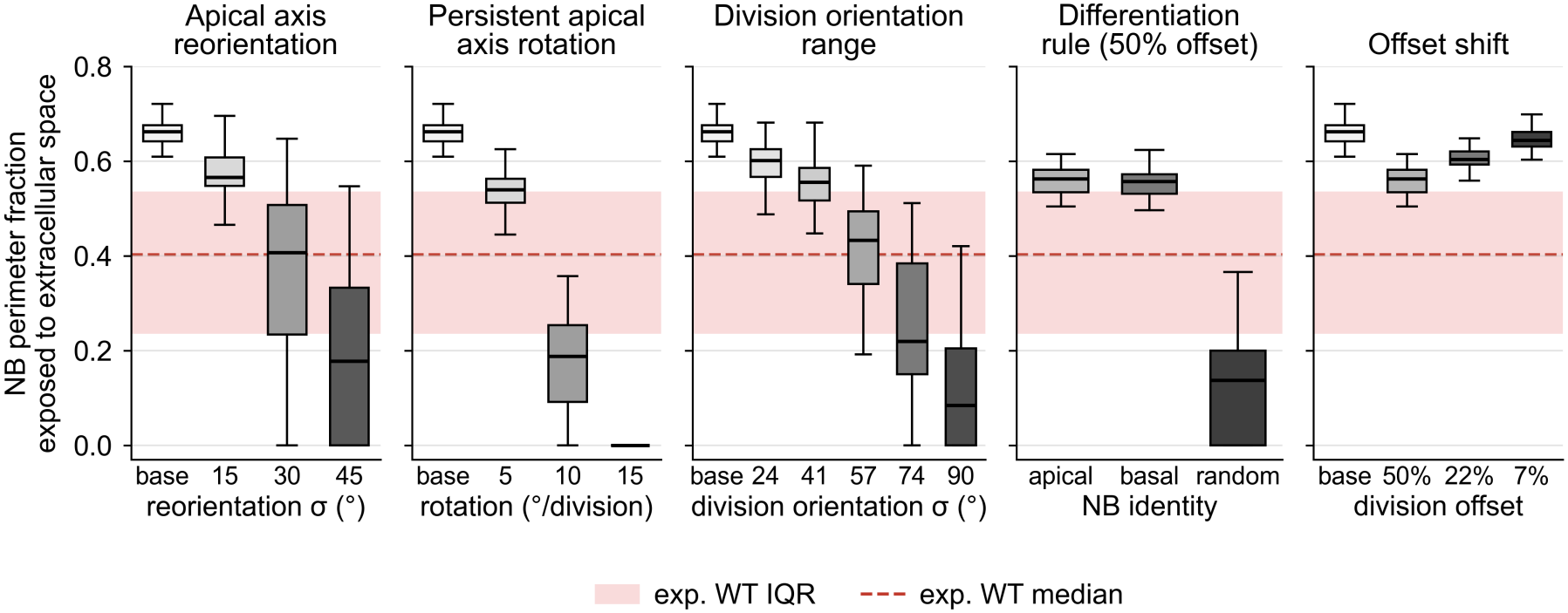
Peripheral NB morphology is sensitive to apical-axis stability and identity assignment and robust to division offset. Fraction of the NB perimeter exposed to extracellular space (STAR Methods) at the end of each simulation, grouped by perturbation: apical-axis reorientation, persistent apical-axis rotation and division orientation range (Fig. 2A–C), differentiation rule at a 50% offset (Fig. 3A) and division offset (Fig. 3B). “Base” is the calibrated WT baseline (93% offset, division orientation *σ* = 8°, no apical-axis reorientation, apical daughter keeps NB identity). In the differentiation-rule group, “apical” is the WT identity rule at a 50% offset and shows the same simulations as the 50% offset box. Darker boxes indicate stronger perturbations; shades are not comparable across groups. Box plots show the median and interquartile range (IQR), with whiskers extending to the most extreme value within 1.5 × IQR. The red dashed line and shaded region show the experimentally measured WT median and IQR (*n* = 60 lineages). *n* = 50 simulations per condition.

Under both the basal GMC and apical GMC conditions, the NB occupied a peripheral position in the resulting lineage (Fig. 3A). In the basal GMC condition the NB was positioned at the apical surface as observed in the WT baseline, and in the apical GMC condition the NB was positioned at the basal surface. NB exposure to extracellular space did not differ significantly between the two rules (median 0.56 in both; Mann–Whitney *p* = 0.29), lower than at the WT baseline (0.66) and higher than in experimentally measured WT lineages (median 0.40, IQR 0.24–0.54; Fig. 4). Consistent assignment of NB identity to one pole is therefore sufficient to produce a peripheral NB. Under the random GMC ruleset, the NB was internalized in the lineage (median exposure 0.14, below the experimental range; Fig. 4). We therefore conclude that fate-position coupling in which the identity of a cell is coupled to its relative location in relation to its other daughter cell is required to achieve the peripheral NB lineage morphology.

### The peripheral NB phenotype persists across all division offsets

WT NBs divide asymmetrically by size. The WT NB is approximately twice as large as its basal GMC. This size asymmetry is generated by positioning the cleavage furrow in a basally shifted position. Mechanistically, the position of the cleavage furrow along the apical–basal axis is set by a spindle-independent pathway in which polarized actomyosin flows bias the furrow basally to produce the characteristic size asymmetry between daughters ^27–31^. The relative timing of myosin flow from the apical and basal cortices can shift this furrow apically or basally along the axis, providing a means of tuning division-plane position ^27,31^. In our model, we implemented cleavage furrow positioning by the *offset shift*, which defines how far the division plane is displaced from the apical end of the NB along the apical/basal axis (Fig. 3 B).

We next asked how strongly lineage organization depends on maintaining the WT asymmetric division offset. To investigate this question, we shifted the division plane from the WT offset of 93% to 50%, 22%, and 7%, spanning the range from strongly asymmetric (WT) to symmetric (50%) to inversely asymmetric (Fig. 3 B). The *in silico* offset parameter also determines how the parent cell volume is partitioned between the two daughters at division (see STAR Methods). Higher offsets allocate a larger fraction of the parent volume to the apical daughter and a smaller fraction to the basal daughter, and lower offsets do the reverse. Because GMCs grow to 1.4 × their birth size before dividing, the larger basal-daughter (GMC) birth volume at lower offsets results in larger non-NB cells throughout the lineage.

For each tested offset, we set the NB growth rate so that NBs took the same time between successive divisions as at the WT baseline (≈ 1.3 h), and the GMC growth rate so that GMCs took the same time to divide at every shifted offset (≈ 8.4 h; Table 2; STAR Methods). The NB critical volume and size target were chosen so that the average NB volume over the cell cycle stayed close to the WT value. Lineage size still differed between offsets (median 29–75 progeny vs. 48 at the WT offset), because the offset changes how much volume each daughter inherits.

**Table 2.**
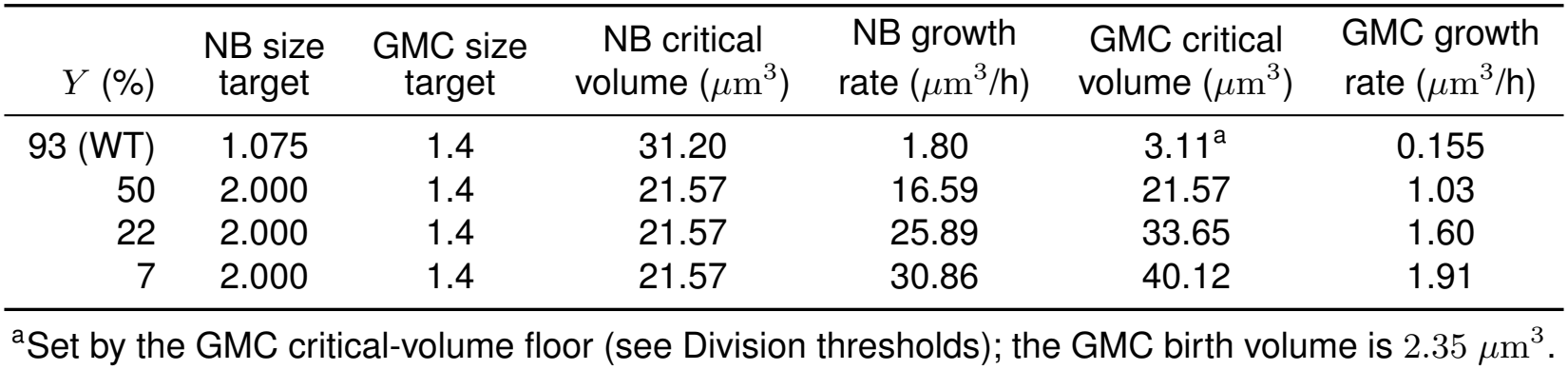
Parameters of the offset perturbations. NB size target *S* and critical volume follow from the offset (see Division offset), with *S* ≤ 2; growth rates give a nominal NB cycle of 1.3 h and GMC cycle of 8.4 h at the shifted offsets. Neurons take their birth volume as their critical volume.

| *Y* (%) | NB size target | GMC size target | NB critical volume (*μ*m<sup>3</sup>) | NB growth rate (*μ*m<sup>3</sup>/h) | GMC critical volume (*μ*m<sup>3</sup>) | GMC growth rate (*μ*m<sup>3</sup>/h) |
|---|---|---|---|---|---|---|
| 93 (WT) | 1.075 | 1.4 | 31.20 | 1.80 | 3.11<sup>a</sup> | 0.155 |
| 50 | 2.000 | 1.4 | 21.57 | 16.59 | 21.57 | 1.03 |
| 22 | 2.000 | 1.4 | 21.57 | 25.89 | 33.65 | 1.60 |
| 7 | 2.000 | 1.4 | 21.57 | 30.86 | 40.12 | 1.91 |

<sup>a</sup>Set by the GMC critical-volume floor (see Division thresholds); the GMC birth volume is 2.35 *μ*m<sup>3</sup>.

Across offsets, NB exposure to extracellular space remained close to the calibrated WT baseline (Fig. 4, 3 B, .56 at 50%, .6 at 22%, .64 at 7% vs baseline .66 at 93%). At the inversely asymmetric offsets, lineages had an elongated, narrow morphology, which we attribute to the larger basal daughters produced under these conditions. These daughter cells expand the lineage along the apical/basal axis which affects the overall shape of the lineage without disrupting the peripheral location of the NB. We conclude that the offset of the division plane is not a major determinant of where the NB is positioned within the lineage.

### Coupling division offset to division orientation produces genotype appropriate rates of symmetric division

In vivo, WT NBs divide with the mitotic spindle tightly aligned to the apical–basal polarity axis and place the division plane basally, at an offset of 93% in our calibrated model, so that every division produces a large apical NB and a small basal GMC. The orientation of the mitotic spindle is regulated by Mushroom body defect (Mud), physically connecting the mitotic spindle with apically-localized Pins. In *mud* mutants, spindle orientation is disrupted and the division orientation varies over a much wider range ^19,26,44,47^. Approximately 15% of *mud* mutant NB divisions are symmetric in size and fate, placing the division plane near the middle of the cell (an offset of ∼ 50%) and producing two NB daughters side by side instead of an NB and a GMC (Fig. 5A) ^19,26,39^. These symmetric divisions occur when the division orientation is strongly misaligned with the apical–basal polarity axis ^25,26^, while divisions oriented close to the axis remain asymmetric in both genotypes. We therefore asked whether a single rule linking the division offset to division orientation could produce the rate of symmetric division observed in each genotype: none in WT and approximately 15% in *mud* mutants.

**Figure 5.**
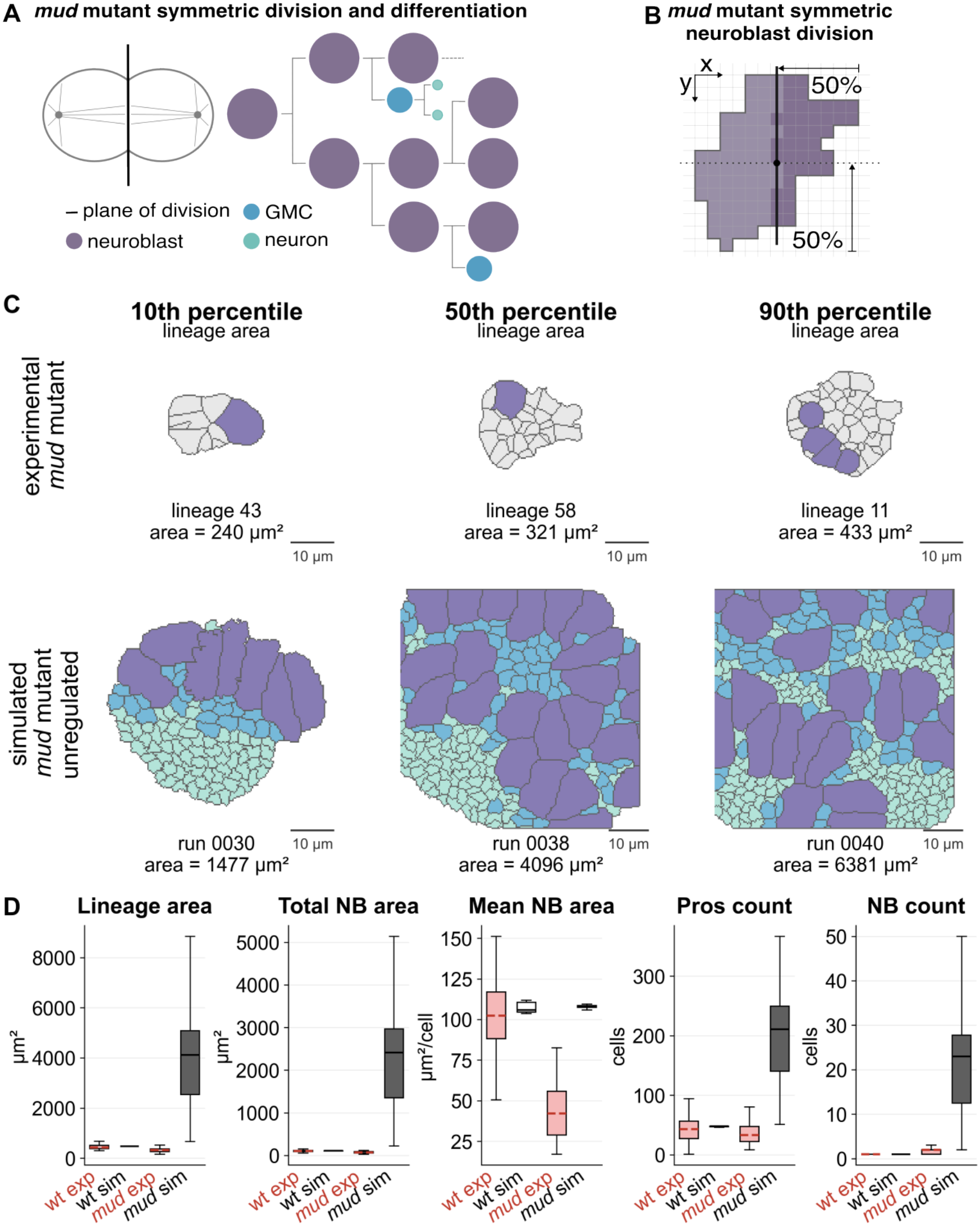
Under WT growth and division rules, *mud* mutant lineages overgrow. **A**. Schematic of *mud* mutant symmetric division and differentiation. A strongly misaligned division places the division plane near the middle of the cell, producing two NB daughters; asymmetric divisions still produce an NB and a GMC, which divides into two neurons. **B**. Implementation of a symmetric NB division in the CPM: the division plane passes through the center of the NB, so each daughter receives about 50% of the parent volume. **C**. Representative experimental and simulated *mud* mutant lineages at the 10th, 50th, and 90th percentiles of lineage area. Simulated lineages use WT growth and division rules with a constant NB division threshold and no growth regulation. **D**. Distributions of the five calibration metrics for WT experimental (wt exp), WT simulated (wt sim), *mud* mutant experimental (mud exp) and unregulated *mud* simulated (mud sim) lineages; experimental groups are labeled in red. Box plots show the median and interquartile range (IQR), with whiskers extending to the most extreme value within 1.5× IQR (*n* = 60 WT and 59 *mud* experimental lineages; *n* = 50 simulations per condition).

As in the WT model, each division is oriented at an angle *θ* from the apical axis, drawn from the genotype’s division orientation range. We set the standard deviation of this division orientation range from measurements of metaphase spindle alignment with the apical Pins crescent ^26^. As before, we set the WT *σ* = 8°. In *mud* mutants, a normal distribution fitted to the measurements of spindle angles of three *mud* alleles ^26^ gave *σ* = 37° (STAR Methods).

A rule linking the offset to *θ* has to meet two constraints: divisions within the WT orientation range should keep the calibrated 93% offset, and strongly misaligned divisions should approach the symmetric 50% offset. We therefore modeled the offset as a logistic function of division orientation (STAR Methods):

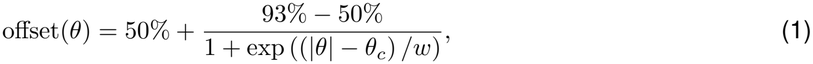

Where *θ*_*c*_ = 55° is the critical division orientation at which the offset switches from asymmetric to symmetric and *w* = 5° sets the width of the transition. The logistic stays at 93% across the orientations WT NBs sample and approaches 50% only for strongly misaligned divisions, so WT lineages under this rule were indistinguishable from lineages with a fixed 93% offset.

Because the offset sets the fraction of the parent’s volume on the apical side of the division plane, strongly rotated divisions produce daughters of similar size. We classify a division as symmetric, with both daughters remaining NBs, when the larger daughter receives less than 71.5% of the parent volume; otherwise the daughter on the basal side of the division plane becomes the GMC, as in WT. We parameterized our logistic function so the predicted rate of symmetric divisions is 13.7% for *mud* mutants and effectively zero for WT (*P* (| *θ* | *>* 55°) *<* 10^−11^), consistent with WT lineages always containing a single NB. In simulations, 11.8–14.7% of *mud* mutant NB divisions were symmetric across all growth-regulation conditions. There were no symmetric divisions across all 1,327 simulated WT divisions.

*mud* NBs repolarize after a symmetric division, but the orientation of a daughter’s apical–basal axis relative to its parent’s has not been measured. As an initial estimate, each daughter NB produced by a symmetric division inherits its parent’s apical axis rotated by an angle drawn from *N* (0°, 30°). Thus, a single division rule, in which the offset is coupled to division orientation, reproduces both the asymmetric divisions of WT and the rate of symmetric divisions observed in *mud* mutants. The two genotypes differ only in their division orientation ranges, each calibrated to experimental data.

### Reducing NB birth size after symmetric divisions does not constrain *mud* mutant lineage overgrowth

Despite having more NBs and therefore greater apparent proliferative potential, *mud* mutant lineages are smaller than WT lineages, with a smaller lineage area and fewer neurons ^39^. Within these lineages, the supernumerary NBs tend to form a single connected cluster (Fig. S3). *mud* mutants therefore present a second multiscale problem: what growth and interaction mechanisms constrain supernumerary NBs and keep them adjacent within mutant lineages? Previous modeling using ordinary differential equations (ODEs) pointed to an unknown regulator that constrains mutant NB lineage overgrowth ^39^. We next used our ABM to explore which cell-scale regulatory mechanisms are sufficient to constrain lineage overgrowth in *mud* mutants.

We first asked whether WT growth and division rules are sufficient to constrain lineage expansion once division geometry is altered as in *mud* mutants. We simulated *mud* mutant lineages with the division offset coupled to division orientation, the *mud* division orientation range *N* (0°, 37°), and the daughter apical-axis rotation after symmetric divisions described above; as in WT, adhesion was equal between all cell types. All growth and division rules were the WT rules, including a constant NB division threshold calibrated to the WT NB division volume (STAR Methods). Under these rules, each daughter of a symmetric division receives roughly between 30% and 70% of the parent volume, compared with 93% for the NB produced by an asymmetric division. These smaller NBs must grow further before they reach the fixed division threshold, which lengthens their first cell cycle. We hypothesized that this delay would be sufficient to constrain lineage expansion.

Surprisingly, simulated *mud* mutant lineages exceeded the experimental *mud* range on all five calibration metrics (Fig. 5D). The model produced approximately twelve times as many NBs as experimental *mud* mutant lineages (mean 21.6 vs. 1.8), about five times as many Pros^+^ cells (200 vs. 37), and about twelve times the lineage area (4,087 vs. 328 *µ*m^2^). They were also approximately nine times larger than experimental WT lineages (4,087 vs. 452 *µ*m^2^, Fig. 5D). Because every NB eventually grows back to the WT division volume, mean NB area stayed at the WT value, more than twice the mean NB area in experimental *mud* mutant lineages (108 vs 46.5 *µ*m^2^; Fig. 5 D). The growth delay after a symmetric division is paid only once, whereas each additional NB proliferates for the rest of the simulation, so the delay cannot offset the extra NBs. This result agrees with our previous ODE modeling ^39^, which also found that the reduced birth size of NBs from symmetric divisions is insufficient to prevent mutant lineage overgrowth. A fixed, WT-calibrated division threshold therefore cannot by itself compensate for the extra NBs produced in *mud* mutant lineages, and an additional growth-regulatory mechanism is required.

### Volume-regulated NB growth combined with birth-size-dependent thresholds brings *mud* mutant lineages close to the experimental range

Two salient differences between *mud* mutant and WT neuroblast lineages are that *mud* mutant lineages have more NBs and that those NBs are, on average, smaller than WT NBs ^39^ (Fig. S1 red data). We interrogated whether regulatory feedback responsive to either of these features could constrain mutant lineage overgrowth.

We implemented two candidate regulatory mechanisms. Under volume-based regulation, NB growth rate is suppressed when NB volume falls below a reference volume and it is accelerated when NB volume exceeds this reference. The reference volume was set to the expected average NB volume during a WT simulation. Under NB-contact regulation, NB growth rate is suppressed by the number of NB neighbors in the simulation via a Hill function. Biologically, volume-based regulation could represent cell-size-sensitive growth machinery, and NB-contact regulation could represent a contact-mediated or diffusible repressive signal exchanged between neuroblasts (see STAR Methods).

We applied each regulatory mechanism under two division threshold rules: the constant division threshold (VCV=0) in which NBs divide upon reaching a division threshold, and a birth-size-dependent threshold (VCV=1) where a NB division-volume threshold is a multiple of the NB’s birth volume (Figure 6A, STAR Methods). The biological intuition for VCV=1 is that the smaller birth size produced by a symmetric division propagates forward across generations: a smaller-born mutant NB has a smaller division threshold, so it divides at a smaller volume, producing daughters that are themselves smaller still, keeping descendants of symmetric divisions persistently smaller across successive cell cycles. We first confirmed that each of the candidate regulatory dynamics reproduced the five calibration metrics within the experimental ranges for WT cell types (Fig. S2).

**Figure 6.**
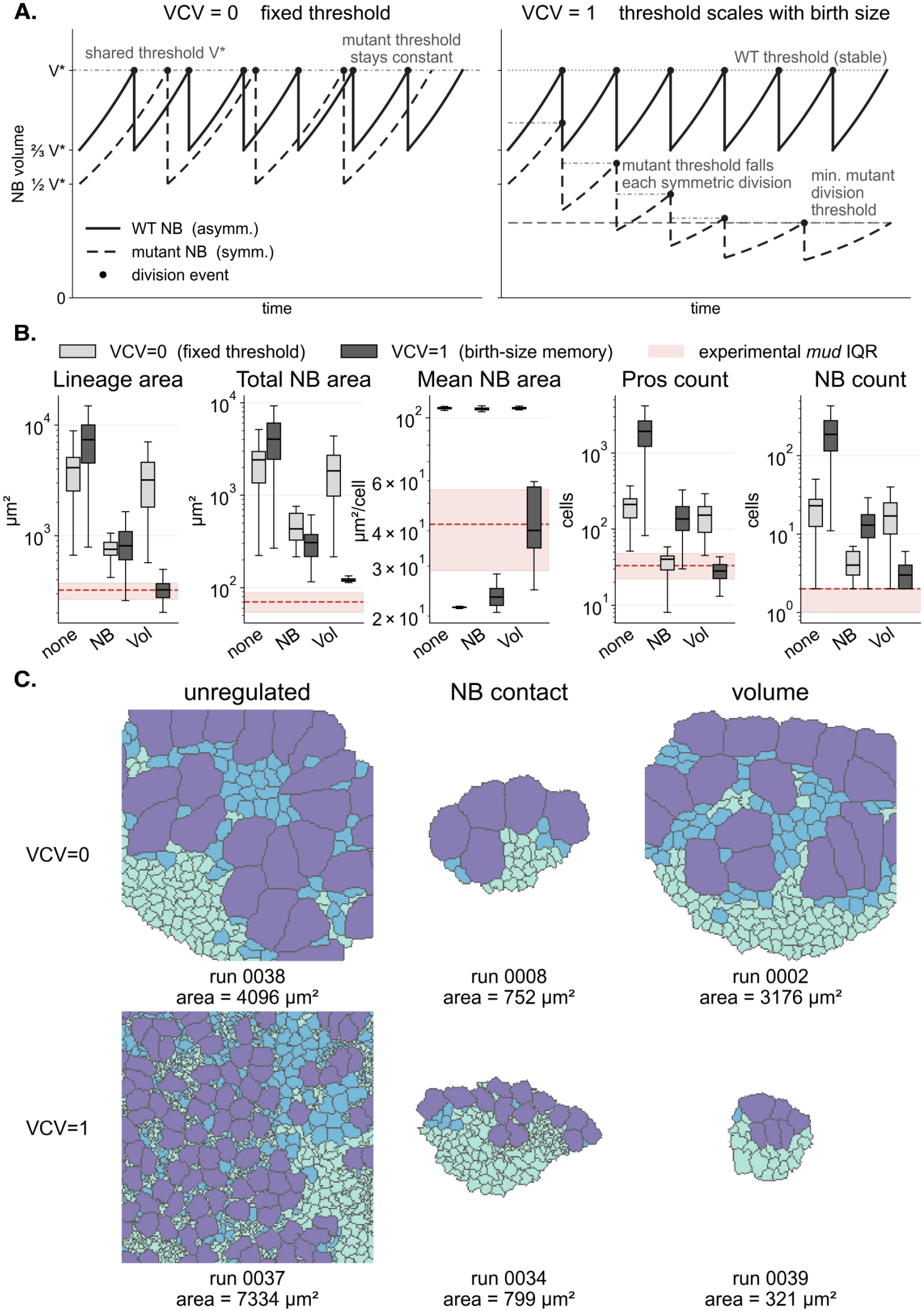
Volume-based regulation with birth-size-dependent division thresholds brings simulated *mud* lineages close to the experimental range. **A**. NB volume over time for a WT NB dividing asymmetrically (solid) and a *mud* NB dividing symmetrically (dashed) under each division-threshold rule. With a fixed threshold (VCV= 0) every NB divides at *V* ^∗^; with a birth-size-dependent threshold (VCV= 1) a mutant NB’s threshold falls with each symmetric division, down to a minimum. **B**. Endpoint calibration metrics for unregulated (none), NB-contact-regulated (NB) and volume-regulated (Vol) lineages under each threshold rule (light, VCV= 0; dark, VCV= 1; log scale; *n* = 50 per condition). Box plots as in Fig. 4; red line and band, experimental *mud* mutant median and IQR (*n* = 59). **C**. The run closest to each condition’s median lineage area, colored as in Fig. 2, at the same scale (60 × 60 *µ*m window; unregulated lineages extend beyond it).

Under the constant division threshold, NBs do not shrink in size across generations (Fig. 6 A, left; Fig. 6 B, light boxes; Fig. 6 C, top row). Mean NB area remained at the WT value with and without regulation. This mean NB area surpassed the smaller average NB size observed in experimental *mud* mutant lineages (Fig. 6 B). Total NB area, lineage area, and NB count at VCV=0 were also above the experimentally measured *mud* range for both regulatory mechanisms, as was the Pros count under volume-based regulation (Fig. 6B). This pattern shows that neither NB contact nor volume-based regulation are sufficient to constrain *mud* mutant lineage overgrowth if *mud* NBs always divide at the same volume threshold.

Under the division threshold that scales with the NB’s birth volume, the smaller starting sizes of symmetric-division descendants propagate forward (Fig. 6 A, right; Fig. 6 B, dark boxes; Fig. 6 C, bottom row). This rule leads to progressively smaller NB volumes until they reach steady state or hit the enforced minimum (Fig. 6 A right). Without regulation, mean NB area at VCV=1 collapsed onto the imposed minimum initial volume floor and the lineages contained many small, rapidly-dividing NBs (Fig. 6 C, bottom left). NB count was much higher than experimentally measured *mud* mutant lineages. The unregulated lineages therefore overshoot the experimental *mud* mutant range under either threshold rule, but in different ways: under VCV=0 by maintaining many WT-sized NBs, and under VCV=1 by producing even more numerous, smaller NBs (Fig. 6 C).

NB-contact regulation constrained NB proliferation but not NB size. Under the constant division threshold, NB-contact regulation reduced the median NB count from 23 to 4 and the Pros^+^ count from 211 to 40, the latter being within the experimentally measured *mud* mutant range (Fig. 6B). Lineage area nevertheless remained more than twice the experimental value (754 vs. 321 *µ*m^2^), because contact repression slows NB growth without changing the volume at which an NB divides: every NB still grew to the WT division volume (mean NB area 107 vs. 42 *µ*m^2^), so four NBs alone covered more area than a typical experimental *mud* mutant lineage. Under the birth-size-dependent threshold, NB-contact regulation reduced the median NB count from 188 to 13, but NBs shrank close to the volume floor and, needing little growth to reach their division threshold, continued to divide rapidly despite repression (Fig. 6C).

Volume-based regulation with a birth-volume-sensitive division threshold was the only condition that constrained mutant lineage area and Pros count. NB contact regulation with VCV=1 produced lineage area and NB count that were above the experimental range and mean NB area below the experimental range. Among the four regulator-threshold combinations tested, volume-based regulation with VCV=1 produced the closest match to the experimental *mud* mutant phenotype across all five calibration metrics simultaneously. Its lineages had a median area of 323 *µ*m^2^ (experimental median 321 *µ*m^2^), 28 Pros^+^ cells (33), and a mean NB area of 40.0 *µ*m^2^ (42.1 *µ*m^2^), all within the experimental interquartile ranges, but still had a higher median number of NBs per lineage than the experimental data (three vs the experimental median two) and a higher total NB area.

Recapitulating the experimental *mud* mutant phenotype in our model therefore requires both a regulatory feedback that responds to NB volume, and a threshold rule that lets the smaller birth size of symmetric-division descendants accumulate across generations. Neither alone is sufficient. When VCV=0, no regulator we tested sustained mean NB area below the WT value, because the absolute division threshold prevents NBs from shrinking generation-to-generation. When VCV=1, the threshold rule that would allow NBs to remain smaller amplifies proliferation in the absence of a compensating regulator, producing lineages with many sub-experimental-sized NBs. Only when volume-based regulation is paired with the birth-size-dependent threshold do simulated *mud* lineages approach the experimental phenotype: lineage area, Pros^+^ count, and mean NB area fall within the experimental range, while NB count and total NB area remain slightly above it.

### NB clustering in regulated *mud* mutant lineages under apical-axis reorientation depends on NB–NB adhesion

A distinctive spatial feature of experimental *mud* mutant lineages is that NBs tend to remain adjacent to one another. Quantitatively, 91.5% of the experimental *mud* mutant lineages we analyzed had all of their NBs in a single connected component (Fig. S3); among lineages with more than one NB, this fraction was 85% (29 of 34; 95% CI 69–95%; Fig. 7B). We asked which features of the model are responsible for NB connectivity in our volume-regulated *mud* simulations under VCV=1.

**Figure 7.**
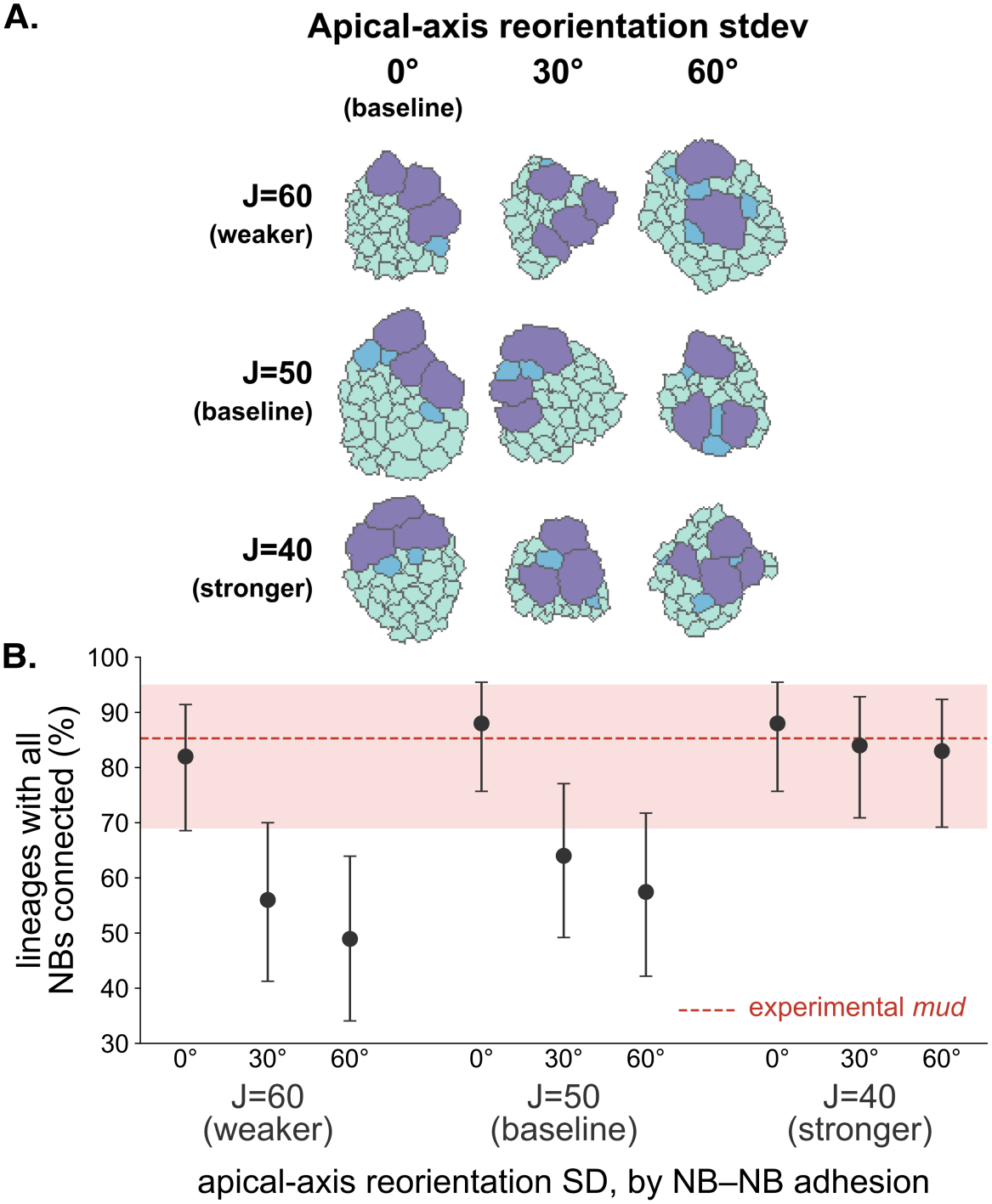
Apical-axis reorientation disperses *mud* NBs unless NB–NB adhesion is strengthened. **A**. Representative *mud* mutant lineages simulated with birth-size-dependent division thresholds and volume-based regulation (Fig. 6), for each combination of NB–NB adhesion (rows) and the SD of apical-axis reorientation per NB division (columns; 0° is the baseline without reorientation). Lower *J* means stronger adhesion. At *J* = 50 (baseline), NB–NB contacts have the same adhesion energy as all other cell–cell contacts; at *J* = 60 NBs adhere to each other more weakly, and at *J* = 40 more strongly, than to other cells. Cells are colored by type, and all lineages are shown at the same scale. Each example is the run closest to the median NB exposure. With reorientation, examples were chosen among runs whose NBs were not all connected at *J* = 60 and *J* = 50, to illustrate dispersal, and among runs whose NBs were all connected at *J* = 40. **B**. Percentage of simulated lineages in which all NBs form a single connected component, for each combination of NB–NB adhesion and apical-axis reorientation. Lineages with a single NB are excluded (*n* = 50 per condition, or 47 at 60°). Points show the percentage and error bars the exact (Clopper–Pearson) 95% confidence interval. The red dashed line and shaded region show experimental *mud* mutant lineages with more than one NB (85%, 29 of 34) and its 95% confidence interval.

In our baseline *mud* model, the NB apical axis is constant through generations. However we found in our exploration of the WT division dynamics that applying random reorientation of the apical axis between divisions according to the normal distribution *N* (0°, 30°) more accurately reproduced experimentally observed NB exposure (Fig. 2A) than holding the NB apical axis constant. We therefore asked whether *mud* NB clustering would persist if *mud* mutant NBs similarly reoriented their apical axes. To investigate this question, we imposed the same apical axis reorientation we introduced in Fig. 2A, in which we rotated each *mud* NB’s apical axis by an angle drawn from *N* (0°, *σ*_*r*_) each time the NB divided. As in the simulations in Fig. 2A, the division axis was then oriented around the new apical axis by an angle drawn from the *mud* mutant division orientation range, *N* (0°, 37°). Each NB retained its new rotated apical axis so that reorientation accumulates across successive NB divisions. As in the baseline model, a daughter NB produced by a symmetric division inherited its parent’s apical axis rotated by an angle drawn from *N* (0°, 30°), and is then reoriented at each of its own divisions.

We compared no reorientation (*σ*_*r*_ = 0°, the baseline) with the WT-like *σ*_*r*_ = 30° and a doubled *σ*_*r*_ = 60° apical axis reorientation distribution. Because rotations are equally likely in either direction, the mean signed rotation is 0°, but the mean absolute magnitude of each rotation is 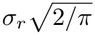 per division, or about 24° for *σ*_*r*_ = 30° and 48° for *σ*_*r*_ = 60°.

To test whether preferential adhesion could be contributing to the NB clustering, we crossed each reorientation level with three NB–NB adhesion strengths(STAR Methods). In the CPM, lower adhesion energies *J* make a contact more favorable: at *J* = 50 (baseline), NB–NB contacts are as favorable as all other cell–cell contacts, at *J* = 60 less favorable (weaker NB–NB adhesion), and at *J* = 40 more favorable (stronger NB–NB adhesion). All simulations used volume-based regulation under VCV=1. We excluded lineages with a single NB, which are connected by definition. All simulated lineages without reorientation and at *σ*_*r*_ = 30° met this criterion, and all but three (47 of 50) at *σ*_*r*_ = 60° met this criterion.

When each NB’s apical axis was held constant through generations, simulated connectivity was consistent with experimental *mud* mutant lineages at every adhesion strength (82–88%; Fisher’s exact test, *p* ≥ 0.75), including the baseline (88%; Fig. 7B). Introducing apical-axis reorientation across generations lowered connectivity. Pooled across adhesion strengths, 86% (129 of 150) of lineages without apical axis reorientation had all NBs connected, compared with 66% (191 of 291) with apical axis reorientation (*p <* 0.001).

Under equal adhesion, WT-like reorientation reduced connectivity to 64%, below the experimental value (*p* = 0.046), and doubling the reorientation reduced it further, to 57% (*p* = 0.008). Pooled across the two reorientation levels, 61% (59 of 97) of equal-adhesion lineages had all NBs connected, below the experimental value (*p* = 0.010). The WT-like reorientation that reproduced NB positioning in WT lineages therefore did not, on its own, reproduce NB clustering in *mud* lineages.

NB–NB adhesion counteracted this effect. With reorientation, connectivity was 53% at *J* = 60, 61% at *J* = 50 and 84% at *J* = 40 (Cochran–Armitage trend test, *p <* 0.001), and both reorientation conditions at *J* = 40 were consistent with the experimental value (83–84%; *p* = 1.0). The adhesion trend was significant under both WT-like (*p* = 0.003) and doubled (*p <* 0.001) apical-axis reorientation, and absent without reorientation (*p* = 0.39). Strengthening NB–NB adhesion relative to baseline restored clustering (*J* = 50 vs. *J* = 40, *p <* 0.001), whereas weakening it did not significantly lower clustering further (*J* = 60 vs. *J* = 50, *p* = 0.31). Together, these results indicate that NB clustering in simulated *mud* lineages is preserved either by a stable apical axis across divisions or, when the apical axis reorients, by modest preferential NB–NB adhesion.

## Discussion

We developed and calibrated a CPM-based agent-based model of the developing *Drosophila* NB lineage that recapitulates the experimentally observed WT lineage scale and composition. To our knowledge, this is the first cellular Potts model of asymmetric cell division in which the daughter cells differ in morphology as a consequence of asymmetric cleavage. A peripheral NB emerged from the calibrated model without being used as a fitting target. We then extended the model to *mud* mutants, coupling the division-plane offset to division orientation so that symmetric divisions arise from the measured *mud* mutant division orientation range, and used it to investigate which regulatory mechanisms are sufficient to constrain *mud* mutant lineage overgrowth and which features of the model produce the experimentally observed NB clustering.

### Consistent apical-axis orientation and fate-position coupling drive peripheral NB localization

Our model allowed us to perturb in isolation components of asymmetric cell division that are mechanistically distinct but difficult to separate experimentally ^19,23,29^. NB position was most sensitive to inconsistency between divisions. Persistent rotation of the apical axis in one direction (from 10° per division) and random assignment of NB identity between the two daughters both internalized the NB. The NB remained peripheral under random reorientation of the apical axis up to about 24° per division (which matched WT NB exposure), division orientation ranges up to about 57°, and every division-plane offset tested.

Cortical polarity in WT NBs is reestablished *de novo* each cell cycle rather than being inherited from the parent NB ^23,48–50^. Our work identifies the absence of persistent directional turning of the apical axis across divisions as the most influential geometric component of WT NB peripheral positioning. The tight consistency of WT NB lineage morphology presumably reflects tight regulation of NB cortical polarity *in vivo*. In the model, our apical-axis rotation perturbation is a phenomenological proxy for a polarity-machinery defect that fails to re-establish polarity in a consistent orientation across cell cycles. Crucially, within each division the model assumes that basal determinants are still correctly localized along the (rotated) axis and that the spindle is still aligned to that axis via Inscuteable-mediated coupling. Under such a defect, NBs would retain their stem identity at each division but could end up positioned inside the lineage rather than at the periphery.

Peripheral localization of stem cells within tissue compartments is a recurring feature of stem-cell-driven systems, occurring in basal epidermal stem cells in mammalian skin and intestinal stem cells at the crypt base ^6,51^. Our results suggest that consistent fate-positioning in which stem identity is always assigned to the daughter at the same pole coupled to a constrained division geometry offers a simple mechanism by which peripheral stem-cell localization can emerge from local cell-scale rules without requiring long-range patterning signals or dedicated adhesion-based architectures. Our model’s prediction that perturbations of polarity establishment should disrupt lineage architecture more strongly than perturbations of division orientation or division plane offset alone may apply beyond *Drosophila* NBs, in any stem-cell system where polarized fate-determinant segregation maintains tissue architecture.

### A single offset–orientation coupling accounts for both asymmetric WT and symmetric *mud* mutant divisions

Coupling the division-plane offset to division orientation with a logistic function allowed a single rule to produce both genotypes’ division outcomes. We set the logistic center so that the measured *mud* mutant division orientation range ^26^ yields the observed rate of symmetric divisions ^39^. The same rule, applied to the narrow WT range, produced essentially no symmetric divisions, consistent with WT lineages containing a single NB, without any genotype-specific adjustment. The size threshold that defines a symmetric division follows from the logistic rather than being fit separately. Biologically, this coupling is consistent with a cleavage furrow positioned independently of the spindle by polarized cortical cues ^29,31^: when the division axis is close to the polarity axis, the furrow is displaced basally, and when the two are nearly orthogonal the cortical cues no longer favor one daughter, so the division becomes size-symmetric. The model predicts that symmetric *mud* mutant divisions arise specifically from divisions oriented more than about 55° from the polarity axis; pairing spindle-angle and daughter-size measurements in individual *mud* mutant divisions would test this hypothesis directly.

### Constraining *mud* mutant lineage scale requires both responsive regulation and birth-size memory

No single regulator–threshold combination we tested matched the experimental *mud* mutant range across all five calibration metrics. The birth-size dependent division threshold condition (VCV=1) without a volume-sensitive regulator produced runaway proliferation of small NBs (Fig. 6). Regulation (volume-based or contact-based) without VCV=1 could not bring NBs to the smaller size observed in experimental *mud* mutant lineages. Only volume-based regulation paired with the birth-size-dependent threshold rule brought all five calibration metrics close to the experimental *mud* mutant range. Division thresholds being a function of birth size is observed across many systems, for example “adder” mechanisms require that a certain amount of volume be added to a cell before it can divide, with that amount being a constant regardless of initial size, causing smaller cells to divide at smaller volumes ^52^. Although *in vivo* cell growth rate is unlikely to be a strict function of cell volume alone ^53^, a simple volume-sensitive growth response, combined with birth-size memory, suffices in our model to predict the *mud* mutant phenotype without requiring *mud*-specific machinery beyond the symmetric-division rule.

### NB clustering in regulated *mud* mutant lineages reflects both apical-axis stability and NB–NB adhesion

In our regulated *mud* lineages, NB connectivity depended on both the stability of the apical axis and the strength of NB–NB adhesion. Without apical-axis reorientation, simulated connectivity matched experimental *mud* mutant lineages at every adhesion strength. Allowing the apical axis to reorient across successive NB divisions lowered connectivity from 86% to 66% of lineages, whether the reorientation was WT-like (68%) or twice as large (63%). With reorientation, connectivity then followed NB–NB adhesion: 53% when NB–NB adhesion was weaker than other cell–cell adhesion, 61% when it was equal (the baseline), and 84% when it was modestly stronger, which matched the experimental level. This effect of adhesion was significant under both WT-like and doubled reorientation and absent without reorientation.

Our model therefore suggests two ways in which NBs in *mud* mutant lineages could remain clustered: NBs could maintain a stable apical-axis orientation across successive divisions, or, if the apical axis reorients as our WT simulations suggest, NBs could adhere modestly more strongly to each other than to other cell types. The endpoint measurements we compared against cannot distinguish between these possibilities. Tracking apical-axis orientation across successive divisions of individual *mud* mutant NBs would help determine whether this stability is maintained *in vivo*, and comparing NB–NB with NB–GMC contact properties would test for preferential adhesion.

Connectivity remained at or above about half of lineages in every condition (49–88%). Because sibling NBs from symmetric divisions are born adjacent, and constrained lineages undergo few further NB divisions that could insert cells between them, some baseline adjacency is likely a structural consequence of the growth regulation, independent of adhesion or apical-axis reorientation.

### Limitations of the study

Our model is two-dimensional, while real lineages develop in 3D. Because we calibrated cell counts against measurements from 3D lineages, our simulated lineages are likely more spatially clustered than their *in vivo* counterparts. This choice was driven by data availability: the angle measurements characterizing how the division plane rotates between divisions were collected in 2D, precluding accurate parameterization of a 3D model. With additional angle measurements, future work could extend this framework to 3D and examine how clustering in three dimensions shapes growth dynamics.

Our *mud* mutant regulatory regimes (volume-based and contact-based) are abstract; the model does not commit to specific underlying molecular mechanisms that would enable these regulatory regimes. These regulatory abstractions were chosen because the most apparent quantitative differences between WT and *mud* mutant lineages are in NB size and NB number. Whether those differences drive the morphological distinctions between genotypes or are themselves downstream of other regulatory mechanisms remains unknown. Here we claim only that regulation based on these factors are sufficient to reproduce the observed morphologies, not that they are necessary nor that they reflect the regulation actually occurring *in vivo*.

Universally, our results establish sufficiency rather than presence. We show that the proposed mechanisms can produce the observed lineage morphologies, but cannot show that the proposed mechanisms are actually operating *in vivo*. Bridging this gap will require experimental validation. The most direct tests would combine live imaging of NB divisions that measure apical-axis dynamics in real lineages with targeted perturbations to adhesion or division geometry. Comparing the resulting clustering phenotypes against the model’s predictions would identify which proposed mechanisms are operating *in vivo*.

### Future directions

The most immediate next steps are experimental tests of two of the model’s central predictions. The first concerns cortical polarity: the model predicts that mutants disrupting cortical polarity (e.g., *bazooka, Inscuteable, Pins*) should produce qualitatively different lineage architectures than mutants that primarily disrupt division orientation (e.g., *mud*), since the two classes of perturbation break different components of the division-geometry machinery. Comparing lineage morphologies across these mutant classes would test this prediction directly. The second concerns size-based regulation: if NB growth is regulated by a volume-sensing mechanism, symmetric-division descendants in *mud* mutant lineages should divide at smaller volumes than WT NBs. Measuring the volumes of *mud* mutant symmetric-division NB descendants at subsequent divisions would either support or rule out the volume-based regime explored here.

The model itself can also be extended to address questions beyond the scope of this study. Extending the framework to 3D (which is feasible with additional measurements of division-plane rotation) would enable direct comparison to *in vivo* lineage architecture and address the spatial-clustering bias introduced by the 2D simplification. Incorporating sub-cellular cell-fate determinants such as Prospero and Deadpan would let the model assess differentiation hypotheses.

## Supporting information

Key Resources Table

## RESOURCE AVAILABILITY

### Lead contact

Requests for further information and resources should be directed to corresponding authors Clemens Cabernard and Neda Bagheri.

### Materials availability

This study did not generate new materials.

### Data and code availability

This paper analyzes existing experimental lineage data ^39^. The segmented microscopy data and simulation outputs and setup files have been deposited at Zenodo under the DOI 10.5281/zenodo.25342883 and are publicly available as of the date of publication. All original code has been deposited at Zenodo and is publicly available as of the date of publication: the ARCADE simulation framework (Version 3.4.0) at the Github Repo: https://github.com/bagherilab/ARCADE, and the analysis code under the DOI 10.5281/zenodo.25533720.

## ACKNOWLEDGMENTS

This work was supported by the Gordon and Betty Moore Foundation (W153243 to SKJ), the National Institites of Health (NIH R35GM148160 to CC), and the Washington Research Foundation (WRF to NB).

## AUTHOR CONTRIBUTIONS

Conceptualization, [S.K.J., D.V., C.C., N.B.]; methodology, [S.K.J., C.C., N.B.]; model development, [S.K.J.]; software, [S.K.J.]; formal analysis, [S.K.J.]; microscopy image segmentation [D.V]; fly lab support [M.H]; writing – original draft, [S.K.J.]; writing – review & editing, [S.K.J., C.C., N.B.]; supervision, [C.C., N.B.]; funding acquisition, [C.C., N.B.].

## DECLARATION OF INTERESTS

The authors declare no competing interests.

## DECLARATION OF GENERATIVE AI AND AI-ASSISTED TECHNOLOGIES

During the preparation of this work, the authors used Claude (Anthropic) and ChatGPT (OpenAI) for code refactoring, code testing, figure construction, and text editing. The authors wrote all initial drafts themselves, and used these tools only to refine existing work. After using these tools, the authors reviewed and edited the content as needed and take full responsibility for the content of the publication.

## SUPPLEMENTAL INFORMATION INDEX

### Document S1

Figures S1–S3 and Table S1.

## STAR METHODS

### Experimental model and study participant details

Experiments used *Drosophila melanogaster* wild-type (AseGal4 ;UAS-cherry::Jupiter (Delgado et al.)) and *mud*^4^ mutant (mud4; AseGal4; UAS-cherry::Jupiter (Delgado et al.)) larvae. Flies were raised on standard food at 25 °C, and larval brains were collected 72–96 h after egg laying.

## Method details

### Immunohistochemistry and imaging

Larvae were dissected by removing the posterior half and inverting the anterior half, removing the organs, and severing the connections between the posterior brain and the mouth parts to minimize stretching of the brain during fixation. Dissected larvae were kept in Schneider’s insect medium until fixation in 4% paraformaldehyde in Schneider’s medium for 20 min on a nutator. Samples were washed three times for 20 min in PBSBT (PBS, 1% BSA, 0.1% Triton X-100) at room temperature. Primary antibodies (key resources table) were diluted in PBSBT and applied overnight at 4 °C on a nutator, followed by three 20-min washes in PBSBT at room temperature. Secondary antibodies (all 1:1000 in PBSBT) were applied overnight at 4 °C, followed by three 20-min washes. Brains were then dissected from the cuticle and mounted in Vectashield on glass slides, in a channel between two coverslip spacers under a third coverslip, and imaged immediately.

### Image segmentation

Dpn^+^ nuclei, Pros^+^ nuclei and whole lineages were segmented in Imaris (version 9.6 or later), either by training the Imaris pixel classifier or by threshold segmentation, and corrected manually where necessary. Axonal projections were cut manually from lineage segmentations so that lineage volume did not depend on imaging depth.

### Experimental lineage dataset and preprocessing

For each brain lobe, the segmented lineage hulls, Dpn^+^ nuclei and Pros^+^ nuclei were exported as VRML (.wrl) meshes and parsed into triangle meshes. The dataset comprised six WT lobes and four *mud* mutant lobes. Pros^+^ nuclei were assigned to a lineage when at least 95% of their vertices fell within the lineage bounding box. Dpn^+^ nuclei were assigned when at least 60% of 20 sampled vertices fell inside the lineage hull. Lineages were excluded if they contained a second connected mesh component of at least 50 faces and volume at least 5.0 (native mesh units), or if no Dpn^+^ nucleus could be assigned. Of 143 segmented WT lineages, 60 were retained (81 had no assigned Dpn^+^ nucleus and 2 were disconnected); of 63 *mud* mutant lineages, 59 were retained (4 had no assigned Dpn^+^ nucleus), containing 1–5 Dpn^+^ cells each.

To compare experimental lineages with the two-dimensional simulations, each retained lineage was projected onto the plane of the first two principal components of its mesh vertices. The projected outline was the union of the projected mesh triangles, buffered by 0.15 *µ*m; when this union was disconnected, the convex hull of the projected vertices was used instead. Each projected lineage was rasterized at 0.3 *µ*m per pixel, matching the simulation lattice. Each Dpn^+^ and Pros^+^ centroid was given a circle with the radius of a sphere of its segmented volume, and pixels inside the lineage outline were partitioned by an additively weighted Voronoi tessellation: pixels inside a Dpn^+^ circle were assigned to the nearest Dpn^+^ centroid, pixels inside only Pros^+^ circles to the nearest Pros^+^ centroid, and all remaining pixels to the cell *i* minimizing ∥*p* − *c*_*i*_ ∥ − *r*_*i*_. This gives, for each lineage, a pixel map of NB (Dpn^+^) and non-NB (Pros^+^) territory analogous to the simulated lineages.

The code used to perform this preprocessing can be found in our code at DOI: 10.5281/zenodo.25533720.

### Cellular Potts model

We modeled NB lineages with a cellular Potts model (CPM) implemented in the agent-based modeling framework ARCADE. The lattice is two-dimensional (one voxel deep) with 0.3 *µ*m voxels; because ARCADE uses a three-dimensional volume formalism, volumes and growth rates are given in *µ*m^3^. Each simulation ran for 2161 ticks of 1 min (≈ 36 h) on a 600 × 600 lattice, except where noted below. Every simulation started from a single NB, with its apical axis along +*y*, at the center of a 600 × 600 lattice. The starting NB had the WT critical volume, *V*_*c*_ = 31.2 *µ*m^3^ (1153 voxels), except in the offset perturbations, where it had the offset-perturbation critical volume, 21.5 *µ*m^3^ (797 voxels; Table 2). Lineages under the 22% and 7% offsets and the inverted and random identity rules extend further, so these were run on larger lattices: 1000 × 1000 with the NB at (500, 900) for the 22% and 7% offsets, 800 × 800 with the NB at (400, 100) for the inverted rule, and 800 × 800 with the NB at the center for the random rule. We ran 50 simulations per condition (random seeds 1–50). Apoptosis is not modeled.

Each lattice site *i* carries a cell identity *σ*_*i*_ of type *τ* (*σ*_*i*_), and lattice updates are accepted or rejected according to the change in the Hamiltonian

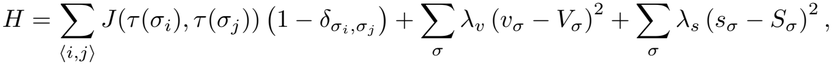

where ⟨*i, j* ⟩ runs over neighboring sites, *J* is the contact energy between two cell types (or a cell and extracellular space), *v*_*σ*_ and *V*_*σ*_ are the current and target volumes of cell *σ*, and *s*_*σ*_ and *S*_*σ*_ are its current perimeter and the perimeter of a voxelized circle of its target volume. A proposed copy is accepted with probability 1 if Δ*H <* 0 and *e*^−Δ*H/T*^ otherwise. A cell’s target volume starts at its critical volume and increases each tick by its growth rate.

Contact energies are 80 between cells and extracellular space and 50 between cells, so lineages remain cohesive; lower *J* means contact is more energetically favorable. In the NB clustering simulations (Figure 7), the NB–NB contact energy was 60 (weaker NB–NB adhesion), 50 (baseline, equal to all other cell–cell contacts) or 40 (stronger NB–NB adhesion). The volume constraint is *λ*_*v*_ = 1, and surface constraints are *λ*_*s*_ = 0.5 for NBs, 1 for GMCs and 2 for neurons, so that cells of different sizes keep comparably smooth, rounded shapes. The temperature *T* = 18 was set by visual calibration so that NBs relax toward round shapes between divisions.

### Growth and division

NBs and GMCs grow at a constant rate (NB, 1.80 *µ*m^3^/h; GMC, 0.155 *µ*m^3^/h) and divide when their volume reaches a size target times their critical volume (1.075 × for NBs, 1.4 × for GMCs). Neurons neither grow nor divide; each neuron’s critical volume is its volume at birth. A GMC divides through its center into two equal neurons.

At each NB division, the division axis is the NB’s apical axis rotated by an angle *θ* drawn from the genotype’s division orientation range: *N* (0°, 8°) for WT, so that approximately 94% of divisions lie within 15° of the polarity axis as reported by Siller et al., ^26^ and *N* (0°, 37°) for *mud* (see Division orientation range in *mud* mutants). The division plane is perpendicular to the division axis and passes through the point at the division offset *Y* along the division axis, measured from the apical end of the cell, and 50% across it. In WT, *Y* = 93%, so the basal daughter receives about 7% of the parent volume. Unless stated otherwise, the basal daughter (the daughter further along the division axis) becomes a GMC and the apical daughter remains an NB.

### Division thresholds

We used two rules for setting a daughter’s critical volume, and therefore its division threshold. Under the constant-threshold rule (volume sensitive critical volume off, or VCV=0), every NB keeps the WT critical volume *V*_*c*,WT_ = 31.2 *µ*m^3^, so all NBs divide at the same absolute volume, 1.075 *V*_*c*,WT_, regardless of their birth size. Under the birth-size-dependent rule (VCV=1), the critical volume of each NB produced by a symmetric division is reset to its birth volume, with a floor of 0.2 *V*_*c*,WT_:

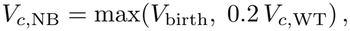

so the smaller birth size produced by a symmetric division carries forward to later divisions, down to the floor. The floor (6.24 *µ*m^3^) represents a minimum viable NB volume and was set to about 41% of the smallest WT NB observed in our data. We chose this default threshold so the NBs could shrink to be smaller than experimentally observed in WT reasonable without collapsing to zero. Under either rule, an NB divides on reaching its size target times its critical volume; only under VCV=1, and above the floor, is this threshold a multiple of the NB’s birth volume. Under VCV=1, a GMC’s critical volume is its birth volume with a floor of 10% of the initial volume of its parent NB, *V*_*c*,GMC_ = max(*V*_birth_, 0.1 *V*_NB,initial_). For WT GMCs the floor applies (3.11 *µ*m^3^, compared with a birth volume of about 2.35 *µ*m^3^); under VCV=0, the GMC critical volume was fixed at the same value, 3.11 *µ*m^3^. WT NBs always divide asymmetrically and are reborn at *V*_*c*,WT_, so the two rules give equivalent WT lineages (mean lineage area 476.1 and 475.7 *µ*m^2^ under VCV=1 and VCV=0). WT simulations in Figures 1–4 used VCV=1.

### Calibration of the WT model

The WT model was calibrated against experimental WT lineages on five endpoint metrics (lineage area, Pros^+^ cell count, Dpn^+^ cell count, total Dpn^+^ area and mean Dpn^+^ area; see Endpoint metrics), together with two cell-cycle constraints from the literature: NB cycles of 45–180 min and GMC cycles longer than 8 h. ^19,38,42,43^ The NB division offset, size target and growth rate were first calibrated jointly, with GMCs required to double before dividing, until NB area, NB cycle duration and Pros^+^ count fell within the experimental distributions. The NB size target was chosen so that the apical daughter of a 93% division is reborn at the NB critical volume (1.075 ≈ 100*/*93). Because lineage area remained above the experimental range, the GMC size target and growth rate were then calibrated jointly against lineage area. The calibrated NB cycle lasts about 1.3 h, and the GMC cycle about 8.0 h. Calibrated values are listed in Table 1.

### Apical-axis reorientation and division orientation range

In the baseline model the apical axis is fixed across divisions. To vary its stability (Figure 2A, B), the NB’s apical axis was rotated at the start of each NB division by an angle drawn from *N* (*µ*_*r*_, *σ*_*r*_), and the division axis was then drawn around the rotated axis as above. The rotated axis is kept, so rotations accumulate across successive divisions. Because rotations are equally likely in either direction, the mean signed rotation is 0°, but the mean magnitude of each rotation is 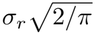 (about 12°, 24°, 36° and 48° for *σ*_*r*_ = 15°, 30°, 45° and 60°). After *n* divisions, the accumulated rotation therefore has standard deviation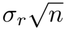, and the division axis, which adds the division orientation range, has standard deviation 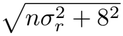 in WT; the expected spreads drawn in Figure 2 (left) were calculated from these expressions, not from simulations. Random reorientation used *µ*_*r*_ = 0° and *σ*_*r*_ = 15°, 30° or 45° (WT) or *σ*_*r*_ = 0°, 30° or 60° (*mud*, Figure 7). Persistent rotation used *σ*_*r*_ = 0° and *µ*_*r*_ = 5°, 10° or 15° per division. To vary the division orientation range around a fixed apical axis (Figure 2C), *θ* was drawn from *N* (0°, *σ*) with *σ* = 24°, 41°, 57°, 74° or 90°.

### Division offset

In the model, the division offset *Y* sets both where the division plane lies and how the parent volume is shared: the apical daughter receives about *Y* % of the parent volume and the basal daughter (100 − *Y*)%. Offset and daughter-size asymmetry therefore cannot be varied independently; a more central plane necessarily produces more similar daughters. With NB size target *S* and critical volume *V*_*c*_, the NB divides at *SV*_*c*_, the apical daughter is born at *SV*_*c*_ *Y/*100, and the basal daughter (GMC) at *SV*_*c*_(1 − *Y/*100). The NB returns to its critical volume after each division when *S* = 100*/Y*.

### Calibration of offset perturbations

For the offset perturbations (Figure 3B), we set NB and GMC parameters at each offset as follows (Table 2). Because a cell that more than doubles between divisions is implausible, we capped the NB size target at *S* ≤ 2. This cap binds for *Y* ≤ 50%, so *S* = 2 and *V*_*c*_ = 21.57 *µ*m^3^ at 50%, 22% and 7%; *V*_*c*_ was chosen so that the mean NB volume over the cell cycle (32.4 *µ*m^3^) matched the WT value. At *Y <* 50% the apical NB is born below its critical volume (9.5 *µ*m^3^ at 22% and 3.0 *µ*m^3^ at 7%) and first expands rapidly toward *V*_*c*_ under the volume constraint. The NB growth rate at each offset was set so that the nominal NB cycle, the volume added between birth and division divided by the growth rate,

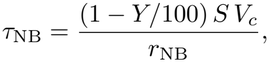

equals the WT value of 1.3 h. The GMC critical volume is the basal daughter’s birth volume, (1 − *Y/*100)*SV*_*c*_, and the GMC growth rate was set so that the nominal GMC cycle, 0.4 *V*_*c*,GMC_*/r*_GMC_, was 8.4 h at every shifted offset, compared with 8.0 h at the WT offset. Realized lineage sizes still differed between offsets (median 29, 40 and 75 progeny at 50%, 22% and 7%, compared with 48 at 93%). All offset simulations used VCV=1.

### Differentiation-rule perturbations

To test whether consistent assignment of NB identity is required for the peripheral NB (Figure 3A), we compared three rules for which daughter becomes the GMC at each asymmetric division: the basal daughter (WT rule), the apical daughter (inverted rule), or either daughter with probability 0.5 (random rule). All three were run at a 50% offset with the 50% offset parameters (Table 2); the WT-rule condition is the same set of simulations as the 50% offset condition. At the WT 93% offset, the inverted and random rules would give NB identity to the small basal daughter, whose critical volume (at least 0.2 *V*_*c*,WT_) would far exceed its birth volume. The volume constraint would then drive a rapid expansion that displaces neighboring cells, confounding the identity perturbation with an artificial size effect; at 50% both daughters are born at similar volumes. The inverted and random rules were simulated on an 800 × 800 lattice.

### *mud* division rules

In both genotypes, the division offset depends on the division orientation *θ* through the logistic function

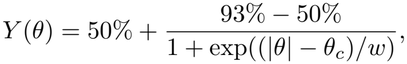

with critical orientation *θ*_*c*_ = 55° and transition width *w* = 5°, so that divisions near the apical axis keep the WT 93% offset and strongly misaligned divisions approach a 50% offset. A division is symmetric, and both daughters remain NBs, when the larger daughter receives less than 71.5% of the parent volume; otherwise the basal daughter becomes a GMC. The 71.5% threshold is the midpoint of the 93% and 50% offsets, which the logistic passes through exactly at | *θ* | = *θ*_*c*_ for any *w*. A division is therefore symmetric when |*θ* |*> θ*_*c*_, and the predicted symmetric-division rate is *P* (| *θ* |*> θ*_*c*_), which depends only on *θ*_*c*_ and the division orientation range, not on *w*. We chose *θ*_*c*_ = 55° so that this rate is 13.7% under the *mud* range, matching the observed frequency of symmetric divisions in *mud* NBs; ^19^ under the WT range it is below 10^−11^. *θ*_*c*_ lies below the ∼ 75° misalignment at which symmetric divisions are observed, ^25^ because a single normal distribution underrepresents the cluster of nearly orthogonal spindles in *mud* mutant NBs; ^26^ the lower *θ*_*c*_ compensates for this. Because daughters are resolved on the lattice, realized daughter volumes can differ slightly from the nominal split; 11.8–14.7% of NB divisions were symmetric across the simulated *mud* conditions. Daughters of a symmetric division take the critical volume set by the threshold rule (see Division thresholds). After a symmetric division, the new NB’s apical axis is the parent’s axis rotated by an angle drawn from *N* (0°, 30°), and the other daughter keeps the parent’s axis. The WT simulations in Figures 1–4 assign fates directly (one NB and one GMC per division). To test the logistic and 71.5% rules in WT, we also ran 50 WT simulations (VCV=1, seeds 1–50) in which the offset and fates were set by these rules with the WT division orientation range. Because | *θ* | under the WT range stays far below *θ*_*c*_, the logistic offset stays above 92.8% for | *θ* | *<* 3*σ*, and every division resolved to the same daughter volumes on the lattice as at the fixed 93% offset; with matched seeds, all 50 lineages were identical to the fixed-offset WT baseline (same lineage area in every run, and the same distributions of all five endpoint metrics and NB exposure).

### Division orientation range in *mud* mutants

The *mud* division orientation range, *N* (0°, 37°), was estimated from the metaphase spindle angles relative to the apical Pins crescent reported by Siller et al. (their Figure 4G), ^26^ pooled across three *mud* alleles (*mud* ^2^, *mud* ^3^ and *mud* ^4^; *n* = 132). Because the reported angles are unsigned, we fixed the mean at 0° and estimated the standard deviation by maximum likelihood under a half-normal distribution.

### NB growth regulation

To test mechanisms that could constrain *mud* lineage growth (Figure 6), the NB growth rate was regulated either by NB volume or by contact with other NBs.

*Volume-based regulation*. Each NB’s growth rate is scaled by a power of its volume relative to a reference volume,

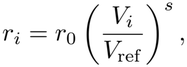

with *s* = 3. *V*_ref_ is the mean volume of a WT NB over its cell cycle, *V*_ref_ = 1.075 *V*_*c*,WT_(1+0.93)*/*2 = 32.4 *µ*m^3^, and is the same for every NB, so smaller NBs grow more slowly and larger NBs grow faster. In the volume-regulated simulations, GMC growth was regulated in the same way, with the GMC’s own critical volume and size target defining its reference volume, *V*_*c*,GMC_(1 + 1.4)*/*2.

*NB-contact regulation*. Each NB’s growth rate is repressed by a Hill function of the number *N*_*i*_ of distinct NBs it touches,

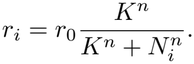

*mud* simulations used *K* = 1 and *n* = 4, so contact with one NB halves growth and contact with two reduces it to 6%.

Each regulator was combined with each division-threshold rule, and every combination was first run in a WT simulation and checked against the WT calibration metrics (Figure S2). No regulators were considered if they pushed WT simulations off any of their calibration metrics. Regulation parameters are listed in Table 3.

**Table 3.** *mud* model and growth-regulation parameters.

| Parameter | Value | Notes |
|---|---|---|
| *mud* division orientation range | *N*(0°, 37°) | fit to Siller et al. <sup>26</sup> |
| Logistic critical orientation *θ*<sub>*c*</sub> | 55° | sets the symmetric-division rate |
| Logistic width *w* | 5° |  |
| Minimum offset | 50% |  |
| Symmetric-division threshold | 71.5% | larger daughter’s share of parent volume |
| New NB apical-axis rotation after symmet-ric division | *N*(0°, 30°) |  |
| Division-threshold rule | VCV=0 or VCV=1 |  |
| NB critical-volume floor (VCV=1) | 0.2 *V*<sub>*c*,WT</sub> | 6.24 *μ*m<sup>3</sup> |
| GMC critical-volume floor (VCV=1) | 0.1 *V*<sub>NB,initial</sub> |  |
| GMC critical volume (VCV=0) | 3.11 *μ*m<sup>3</sup> |  |
| Volume-regulation exponent *s* | 3 |  |
| NB reference volume *V*<sub>ref</sub> | 32.4 *μ*m<sup>3</sup> |  |
| NB-contact half-maximal count *K* | 1 |  |
| NB-contact Hill exponent *n* | 4 |  |

### Quantification and statistical analysis

All analyses used the final time point of each simulation and the processed experimental lineages. Areas were converted from pixels to *µ*m^2^ using 0.09 *µ*m^2^ per pixel.

### Endpoint metrics

For each lineage we computed five metrics: lineage area, the number of Pros^+^ cells (GMCs and neurons in simulations), the number of Dpn^+^ cells (NBs), total Dpn^+^ area and mean Dpn^+^ area. Simulated metrics were computed from cell voxel lists. Experimental Dpn^+^ and Pros^+^ areas were computed from the Voronoi territories of the projected lineages.

### NB exposure

To quantify how peripheral the NB is, we calculated the percentage of voxels on the periphery of the NB that were adjacent to extracellular matrix vs another cell:

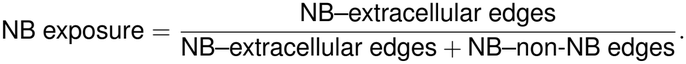

Higher values indicate a more peripheral NB. The same calculation was applied to the projected experimental WT lineages.

### NB connectivity

A simulated lineage was classified as connected when all of its NB pixels formed a single connected component. For experimental *mud* mutant lineages, two Dpn^+^ nuclei were considered adjacent when the minimum distance between their segmented surfaces was at most 5 *µ*m, because Dpn marks nuclei rather than whole cells. This threshold was set from visual inspection of the *mud* lineages. We chose a threshold that counts NBs as adjacent when the gap between their nuclei could plausibly be filled by their cytoplasm (about 2.5 *µ*m around each nucleus), while excluding NBs that were clearly separated. A lineage was connected when the resulting adjacency graph had one component. Lineages with a single NB are connected by definition and were excluded from connectivity comparisons.

### Symmetric divisions

We counted simulated NB divisions from the lineage records of each simulation, which store the parent of every cell. Each NB division adds one new cell, so the number of cells with an NB parent gives the total number of NB divisions. A division was counted as symmetric if the new cell was also an NB, and as asymmetric if it was a GMC. The WT count used the 50 WT simulations run with the logistic offset and 71.5% fate rules (see *mud* division rules), which contained 1,327 NB divisions in total. For *mud* mutants, we computed the fraction of NB divisions that produced two NBs separately for each of the six *mud* conditions (VCV=0 and VCV=1, each unregulated, NB contact-regulated and volume-regulated; 50 simulations each); it ranged from 11.8% to 14.7% (Table S1F).

### Representative lineages

Representative lineages were chosen by rule. Figures 1C and 5C show the experimental and simulated lineages closest to the 10th, 50th and 90th percentiles of lineage area. Figures 2 and 3 show, for each condition, the simulation closest to the condition’s median NB exposure. Figure 6C shows the simulation closest to each condition’s median lineage area. Figure 7A shows the simulation closest to each condition’s median NB exposure among simulations with the condition’s majority connectivity outcome.

### Statistics

*n* denotes simulations (50 per condition, seeds 1–50) or experimental lineages (60 WT and 59 *mud*); exact *n* values are given in the figure legends. Summary values in the text are means ± standard deviation (SD) where given with ±, and medians where stated; bracketed ranges after a median are the IQR. Box plots show the median and interquartile range (IQR), with whiskers extending to the most extreme value within 1.5 × IQR. A simulated condition was considered within the experimental range when its median lay inside the experimental IQR; for the WT calibration we also checked that each simulated mean lay within one SD of the experimental mean (Figure S1). NB exposure distributions (Figure 4) are descriptive; the WT and inverted identity rules were compared with a two-sided Mann–Whitney *U* test. Connectivity proportions were compared with experiment and between conditions using two-sided Fisher’s exact tests on 2 × 2 tables of connected and not-connected lineages. For pooled comparisons, lineages were combined across the stated conditions before testing: across the three adhesion strengths to compare no reorientation with reorientation, across the two reorientation levels to compare *J* = 50 with experiment, and across the two reorientation levels for the pairwise adhesion comparisons (*J* = 60 vs. *J* = 50, *J* = 50 vs. *J* = 40). Trends across the three NB–NB adhesion strengths were tested with the two-sided Cochran–Armitage test for trend (normal approximation, with equally spaced scores 0, 1 and 2 for *J* = 60, 50 and 40), separately at each reorientation level and with the two reorientation levels pooled. 95% confidence intervals for proportions, simulated and experimental, are exact Clopper–Pearson intervals. No correction for multiple comparisons was applied; *p* values are reported individually. Analyses used Python (NumPy, SciPy, pandas); significance was defined as *p <* 0.05. Summary values for every condition, and the counts and exact *p* values for every statistical test, are given in Table S1. The code for these calculations is available at the DOI 10.5281/zenodo.25533720 (`analysis/stats.py` for the confidence intervals and trend test, and `analysis/plotting/` for the tests run for each figure), and `make_figures.py` writes all of the values to `figures/statistics.txt`.

## Supplementary Material

**Figure S1.**
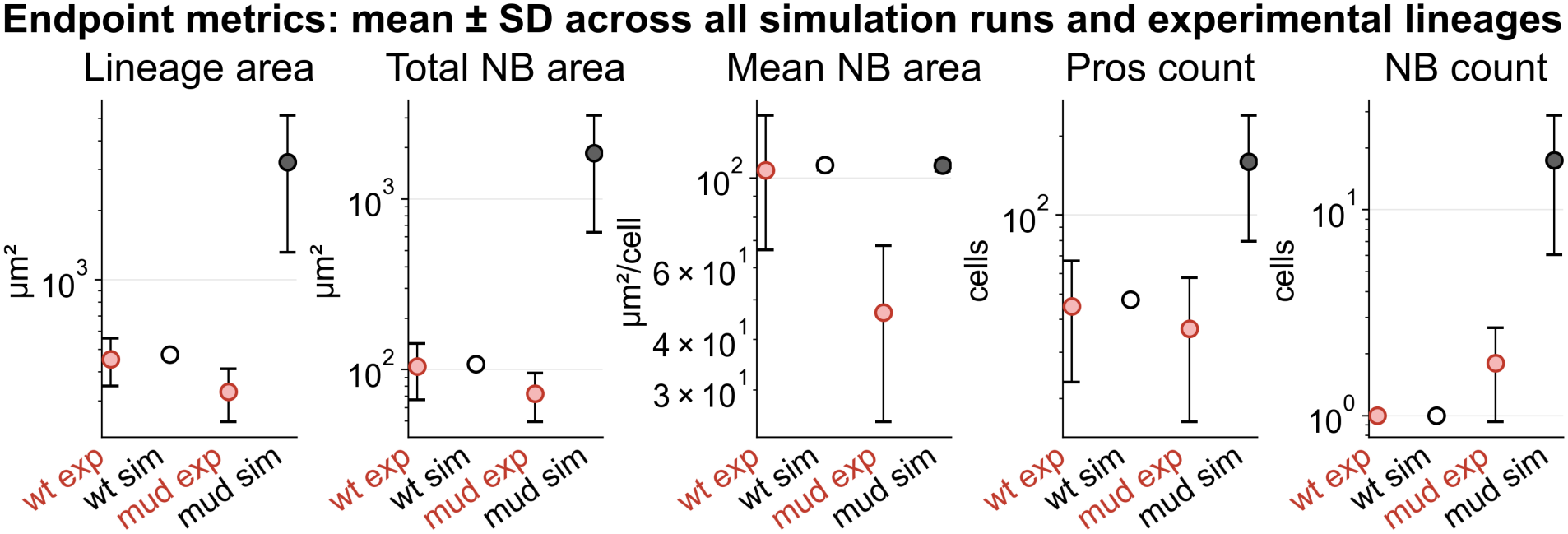
Endpoint metrics for experimental and simulated WT and *mud* mutant lineages. Mean ± SD of five lineage endpoint metrics across experimental WT (wt exp), WT simulation (wt sim), experimental *mud* mutant (mud exp), and unregulated *mud* mutant simulation (mud sim). Metrics shown are total lineage area, total neuroblast (NB) area, mean per-NB area, Prospero-positive (Pros) cell count, and NB count. Colored markers indicate experimental groups. Y axis is log-scaled.

**Figure S2.**
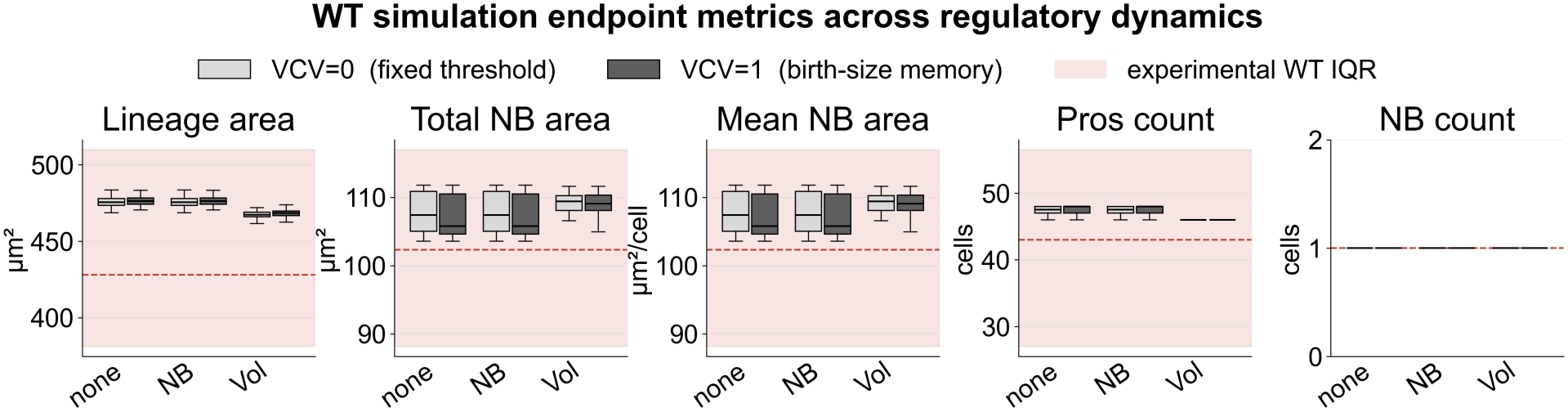
Regulated WT simulations remain within the experimental WT IQR. Calibration metrics at the end of WT simulations without growth regulation (none), with NB-contact regulation (NB) or with volume-based regulation (Vol), under the constant (VCV=0) and birth-size-dependent (VCV=1) division thresholds (*n* = 50 simulations per condition). Box plots show the median and IQR, with whiskers extending to the most extreme value within 1.5 × IQR. Dashed red lines and shading show the experimental WT median and IQR (*n* = 60 lineages). The unregulated and NB-contact results are identical because WT lineages contain only one NB.

**Figure S3.**
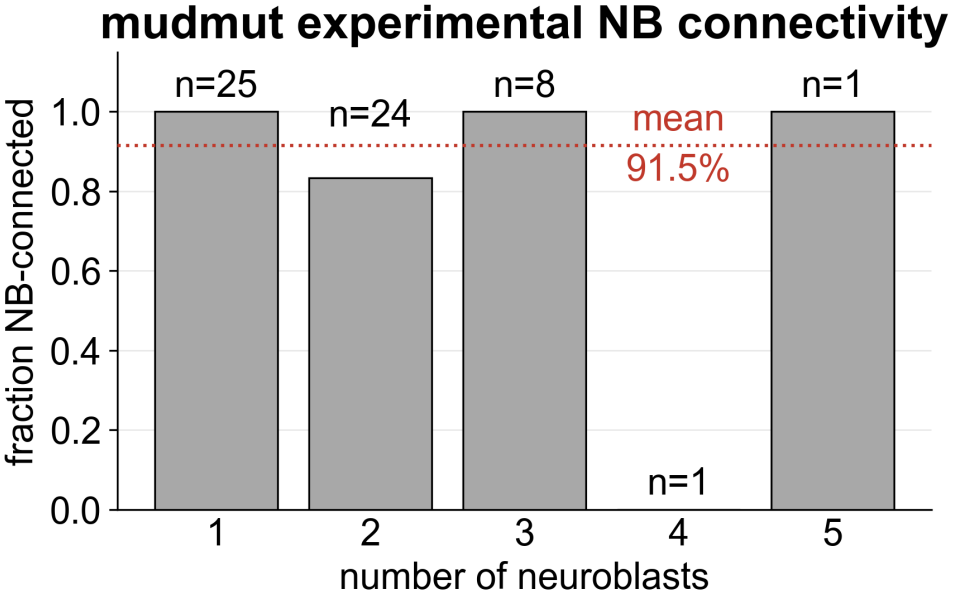
Rate of NB connectivity in *mud* mutant experimental lineages. Bar chart showing the fraction of lineages in which all neuroblasts in a lineage are adjacent, grouped by the number of neuroblasts per lineage (*n* values shown on bars; 59 lineages total). The dotted red line indicates the overall mean fraction (91.5%). Neuroblasts remain adjacent in the large majority of *mud* mutant lineages regardless of lineage size.

**Table S1.**
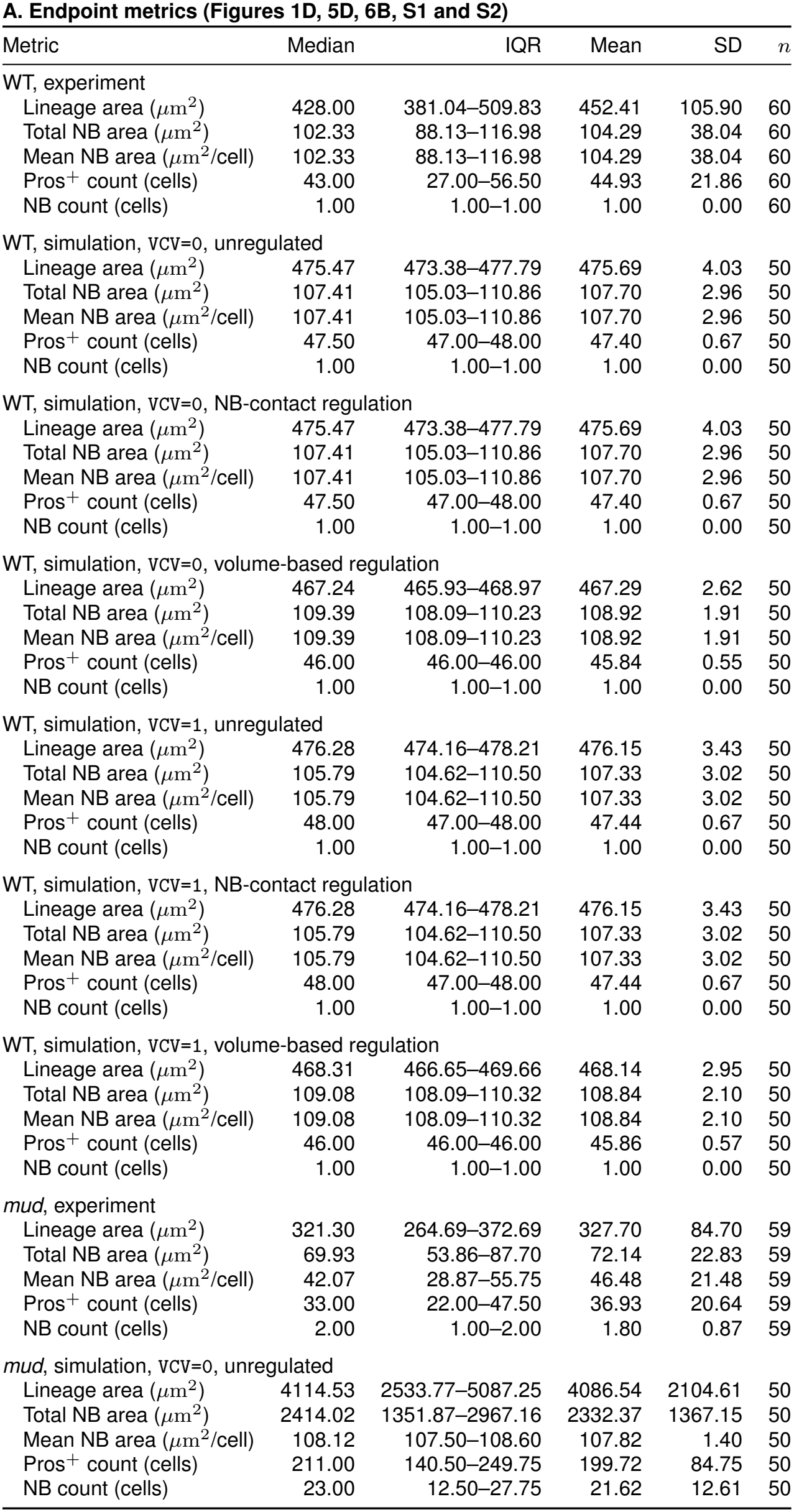
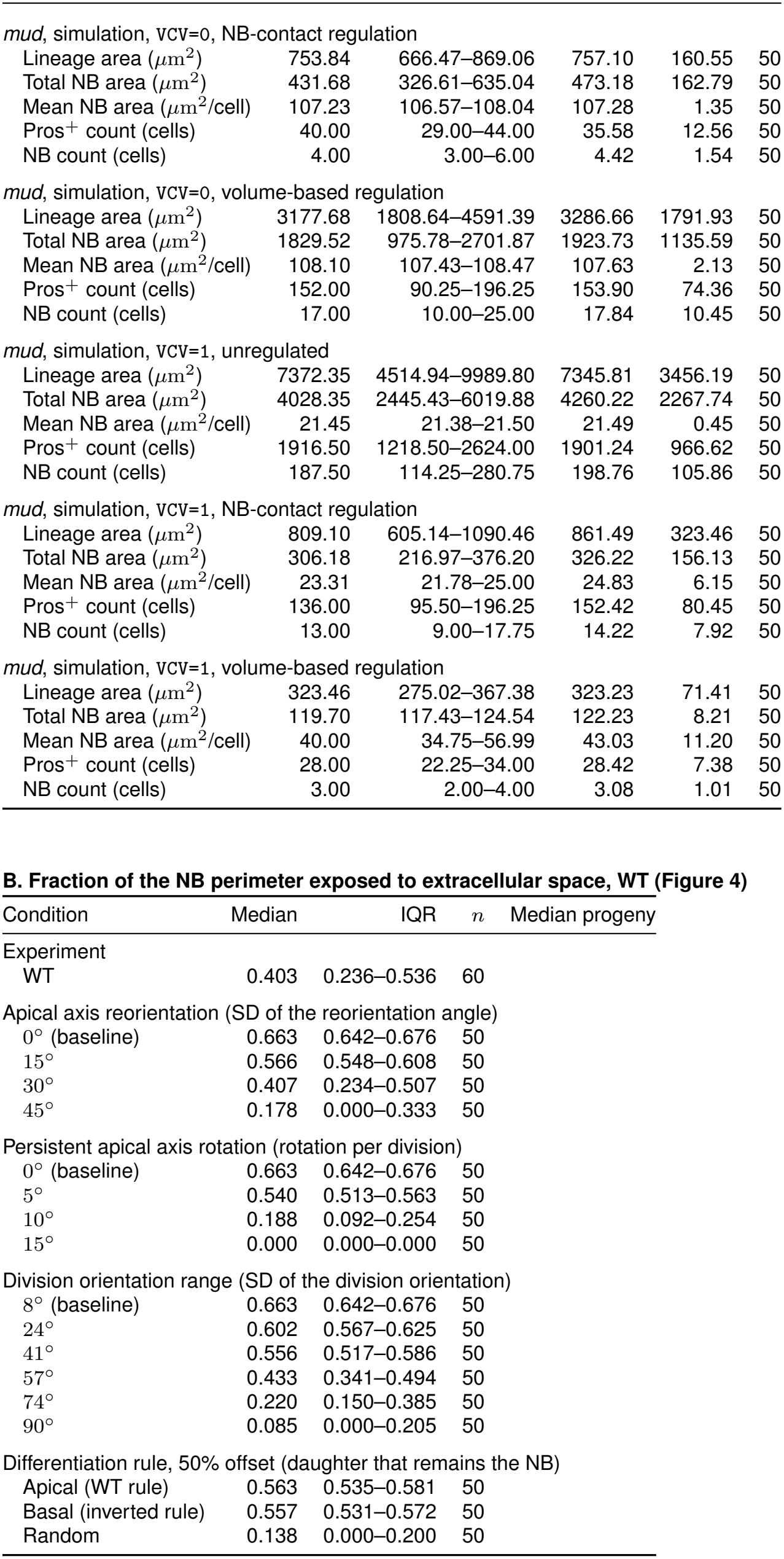
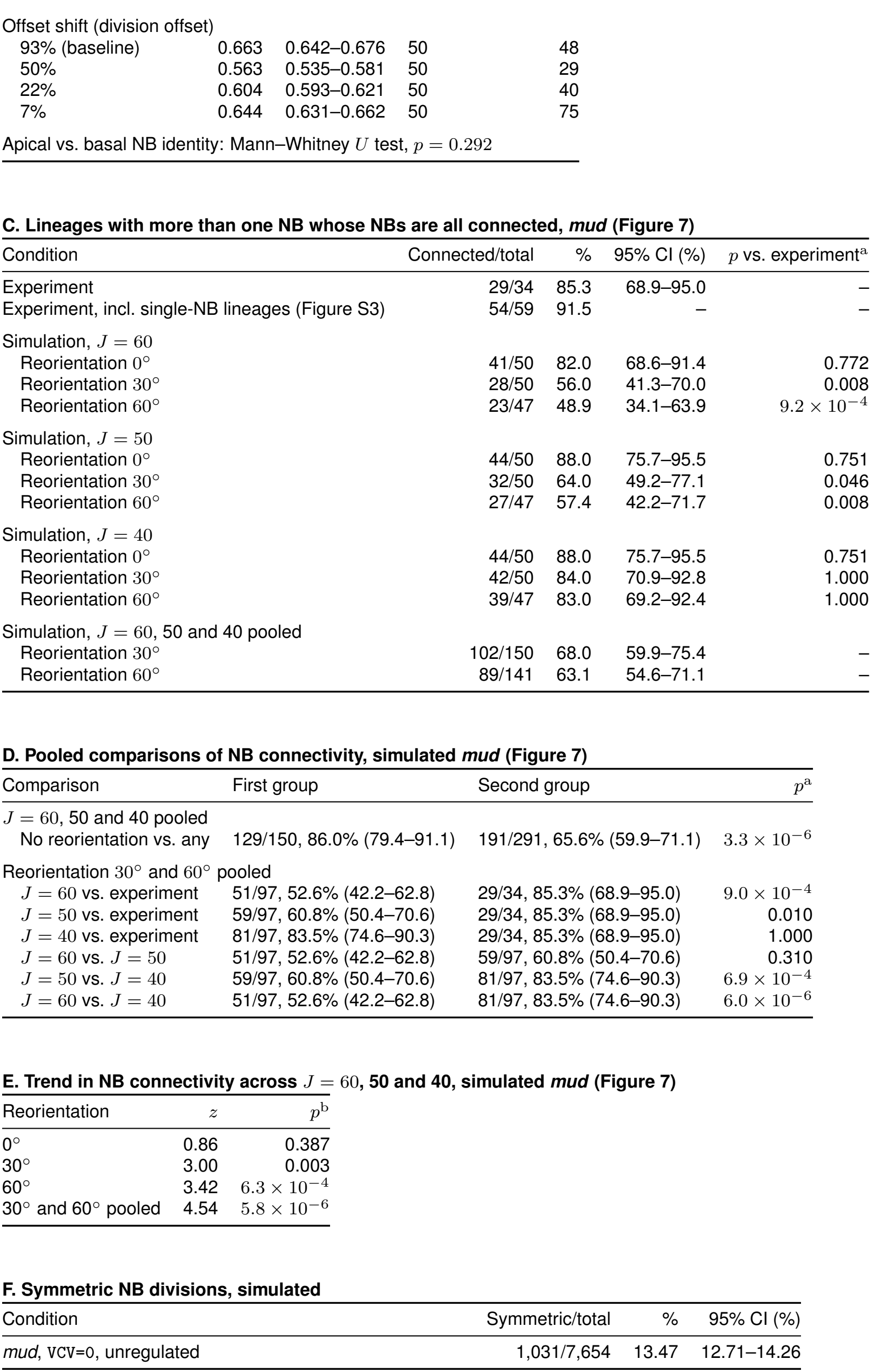
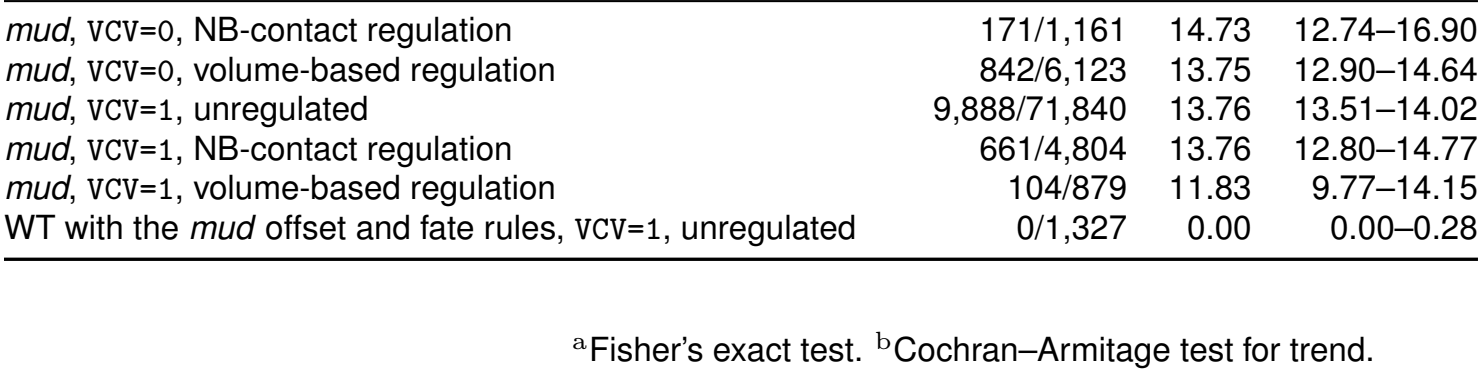
Summary statistics and statistical tests. IQR, interquartile range; SD, standard deviation; CI, confidence interval; *n*, number of simulations or experimental lineages. VCV=0, constant division threshold; VCV=1, birth-size-dependent division threshold. *J*, NB–NB adhesion parameter; a lower *J* is stronger adhesion. All tests are two-sided, and *p* values are not corrected for multiple comparisons (see Statistics).

| **A. Endpoint metrics (Figures 1D, 5D, 6B, S1 and S2)** |  |  |  |  |  |
| Metric | Median | IQR | Mean | SD | *n* |
|---|---|---|---|---|---|
| WT, experiment |  |  |  |  |  |
| Lineage area (µm<sup>2</sup>) | 428.00 | 381.04–509.83 | 452.41 | 105.90 | 60 |
| Total NB area (µm<sup>2</sup>) | 102.33 | 88.13–116.98 | 104.29 | 38.04 | 60 |
| Mean NB area (µm<sup>2</sup>/cell) | 102.33 | 88.13–116.98 | 104.29 | 38.04 | 60 |
| Pros<sup>+</sup> count (cells) | 43.00 | 27.00–56.50 | 44.93 | 21.86 | 60 |
| NB count (cells) | 1.00 | 1.00–1.00 | 1.00 | 0.00 | 60 |
| WT, simulation, VCV=0, unregulated |  |  |  |  |  |
| Lineage area (µm<sup>2</sup>) | 475.47 | 473.38–477.79 | 475.69 | 4.03 | 50 |
| Total NB area (µm<sup>2</sup>) | 107.41 | 105.03–110.86 | 107.70 | 2.96 | 50 |
| Mean NB area (µm<sup>2</sup>/cell) | 107.41 | 105.03–110.86 | 107.70 | 2.96 | 50 |
| Pros<sup>+</sup> count (cells) | 47.50 | 47.00–48.00 | 47.40 | 0.67 | 50 |
| NB count (cells) | 1.00 | 1.00–1.00 | 1.00 | 0.00 | 50 |
| WT, simulation, VCV=0, NB-contact regulation |  |  |  |  |  |
| Lineage area (µm<sup>2</sup>) | 475.47 | 473.38–477.79 | 475.69 | 4.03 | 50 |
| Total NB area (µm<sup>2</sup>) | 107.41 | 105.03–110.86 | 107.70 | 2.96 | 50 |
| Mean NB area (µm<sup>2</sup>/cell) | 107.41 | 105.03–110.86 | 107.70 | 2.96 | 50 |
| Pros<sup>+</sup> count (cells) | 47.50 | 47.00–48.00 | 47.40 | 0.67 | 50 |
| NB count (cells) | 1.00 | 1.00–1.00 | 1.00 | 0.00 | 50 |
| WT, simulation, VCV=0, volume-based regulation |  |  |  |  |  |
| Lineage area (µm<sup>2</sup>) | 467.24 | 465.93–468.97 | 467.29 | 2.62 | 50 |
| Total NB area (µm<sup>2</sup>) | 109.39 | 108.09–110.23 | 108.92 | 1.91 | 50 |
| Mean NB area (µm<sup>2</sup>/cell) | 109.39 | 108.09–110.23 | 108.92 | 1.91 | 50 |
| Pros<sup>+</sup> count (cells) | 46.00 | 46.00–46.00 | 45.84 | 0.55 | 50 |
| NB count (cells) | 1.00 | 1.00–1.00 | 1.00 | 0.00 | 50 |
| WT, simulation, VCV=1, unregulated |  |  |  |  |  |
| Lineage area (µm<sup>2</sup>) | 476.28 | 474.16–478.21 | 476.15 | 3.43 | 50 |
| Total NB area (µm<sup>2</sup>) | 105.79 | 104.62–110.50 | 107.33 | 3.02 | 50 |
| Mean NB area (µm<sup>2</sup>/cell) | 105.79 | 104.62–110.50 | 107.33 | 3.02 | 50 |
| Pros<sup>+</sup> count (cells) | 48.00 | 47.00–48.00 | 47.44 | 0.67 | 50 |
| NB count (cells) | 1.00 | 1.00–1.00 | 1.00 | 0.00 | 50 |
| WT, simulation, VCV=1, NB-contact regulation |  |  |  |  |  |
| Lineage area (µm<sup>2</sup>) | 476.28 | 474.16–478.21 | 476.15 | 3.43 | 50 |
| Total NB area (µm<sup>2</sup>) | 105.79 | 104.62–110.50 | 107.33 | 3.02 | 50 |
| Mean NB area (µm<sup>2</sup>/cell) | 105.79 | 104.62–110.50 | 107.33 | 3.02 | 50 |
| Pros<sup>+</sup> count (cells) | 48.00 | 47.00–48.00 | 47.44 | 0.67 | 50 |
| NB count (cells) | 1.00 | 1.00–1.00 | 1.00 | 0.00 | 50 |
| WT, simulation, VCV=1, volume-based regulation |  |  |  |  |  |
| Lineage area (µm<sup>2</sup>) | 468.31 | 466.65–469.66 | 468.14 | 2.95 | 50 |
| Total NB area (µm<sup>2</sup>) | 109.08 | 108.09–110.32 | 108.84 | 2.10 | 50 |
| Mean NB area (µm<sup>2</sup>/cell) | 109.08 | 108.09–110.32 | 108.84 | 2.10 | 50 |
| Pros<sup>+</sup> count (cells) | 46.00 | 46.00–46.00 | 45.86 | 0.57 | 50 |
| NB count (cells) | 1.00 | 1.00–1.00 | 1.00 | 0.00 | 50 |
| *mud*, experiment |  |  |  |  |  |
| Lineage area (µm<sup>2</sup>) | 321.30 | 264.69–372.69 | 327.70 | 84.70 | 59 |
| Total NB area (µm<sup>2</sup>) | 69.93 | 53.86–87.70 | 72.14 | 22.83 | 59 |
| Mean NB area (µm<sup>2</sup>/cell) | 42.07 | 28.87–55.75 | 46.48 | 21.48 | 59 |
| Pros<sup>+</sup> count (cells) | 33.00 | 22.00–47.50 | 36.93 | 20.64 | 59 |
| NB count (cells) | 2.00 | 1.00–2.00 | 1.80 | 0.87 | 59 |
| *mud*, simulation, VCV=0, unregulated |  |  |  |  |  |
| Lineage area (µm<sup>2</sup>) | 4114.53 | 2533.77–5087.25 | 4086.54 | 2104.61 | 50 |
| Total NB area (µm<sup>2</sup>) | 2414.02 | 1351.87–2967.16 | 2332.37 | 1367.15 | 50 |
| Mean NB area (µm<sup>2</sup>/cell) | 108.12 | 107.50–108.60 | 107.82 | 1.40 | 50 |
| Pros<sup>+</sup> count (cells) | 211.00 | 140.50–249.75 | 199.72 | 84.75 | 50 |
| NB count (cells) | 23.00 | 12.50–27.75 | 21.62 | 12.61 | 50 |
| *mud*, simulation, VCV=0, NB-contact regulation |  |  |  |  |  |
| Lineage area (µm<sup>2</sup>) | 753.84 | 666.47–869.06 | 757.10 | 160.55 | 50 |
| Total NB area (µm<sup>2</sup>) | 431.68 | 326.61–635.04 | 473.18 | 162.79 | 50 |
| Mean NB area (µm<sup>2</sup>/cell) | 107.23 | 106.57–108.04 | 107.28 | 1.35 | 50 |
| Pros<sup>+</sup> count (cells) | 40.00 | 29.00–44.00 | 35.58 | 12.56 | 50 |
| NB count (cells) | 4.00 | 3.00–6.00 | 4.42 | 1.54 | 50 |
| *mud*, simulation, VCV=0, volume-based regulation |  |  |  |  |  |
| Lineage area (µm<sup>2</sup>) | 3177.68 | 1808.64–4591.39 | 3286.66 | 1791.93 | 50 |
| Total NB area (µm<sup>2</sup>) | 1829.52 | 975.78–2701.87 | 1923.73 | 1135.59 | 50 |
| Mean NB area (µm<sup>2</sup>/cell) | 108.10 | 107.43–108.47 | 107.63 | 2.13 | 50 |
| Pros<sup>+</sup> count (cells) | 152.00 | 90.25–196.25 | 153.90 | 74.36 | 50 |
| NB count (cells) | 17.00 | 10.00–25.00 | 17.84 | 10.45 | 50 |
| *mud*, simulation, VCV=1, unregulated |  |  |  |  |  |
| Lineage area (µm<sup>2</sup>) | 7372.35 | 4514.94–9989.80 | 7345.81 | 3456.19 | 50 |
| Total NB area (µm<sup>2</sup>) | 4028.35 | 2445.43–6019.88 | 4260.22 | 2267.74 | 50 |
| Mean NB area (µm<sup>2</sup>/cell) | 21.45 | 21.38–21.50 | 21.49 | 0.45 | 50 |
| Pros<sup>+</sup> count (cells) | 1916.50 | 1218.50–2624.00 | 1901.24 | 966.62 | 50 |
| NB count (cells) | 187.50 | 114.25–280.75 | 198.76 | 105.86 | 50 |
| *mud*, simulation, VCV=1, NB-contact regulation |  |  |  |  |  |
| Lineage area (µm<sup>2</sup>) | 809.10 | 605.14–1090.46 | 861.49 | 323.46 | 50 |
| Total NB area (µm<sup>2</sup>) | 306.18 | 216.97–376.20 | 326.22 | 156.13 | 50 |
| Mean NB area (µm<sup>2</sup>/cell) | 23.31 | 21.78–25.00 | 24.83 | 6.15 | 50 |
| Pros<sup>+</sup> count (cells) | 136.00 | 95.50–196.25 | 152.42 | 80.45 | 50 |
| NB count (cells) | 13.00 | 9.00–17.75 | 14.22 | 7.92 | 50 |
| *mud*, simulation, VCV=1, volume-based regulation |  |  |  |  |  |
| Lineage area (µm<sup>2</sup>) | 323.46 | 275.02–367.38 | 323.23 | 71.41 | 50 |
| Total NB area (µm<sup>2</sup>) | 119.70 | 117.43–124.54 | 122.23 | 8.21 | 50 |
| Mean NB area (µm<sup>2</sup>/cell) | 40.00 | 34.75–56.99 | 43.03 | 11.20 | 50 |
| Pros<sup>+</sup> count (cells) | 28.00 | 22.25–34.00 | 28.42 | 7.38 | 50 |
| NB count (cells) | 3.00 | 2.00–4.00 | 3.08 | 1.01 | 50 |
| **B. Fraction of the NB perimeter exposed to extracellular space, WT (Figure 4)** |  |  |  |  |  |
| Condition | Median | IQR | *n* | Median progeny |  |
| Experiment |  |  |  |  |  |
| WT | 0.403 | 0.236–0.536 | 60 |  |  |
| Apical axis reorientation (SD of the reorientation angle) |  |  |  |  |  |
| 0° (baseline) | 0.663 | 0.642–0.676 | 50 |  |  |
| 15° | 0.566 | 0.548–0.608 | 50 |  |  |
| 30° | 0.407 | 0.234–0.507 | 50 |  |  |
| 45° | 0.178 | 0.000–0.333 | 50 |  |  |
| Persistent apical axis rotation (rotation per division) |  |  |  |  |  |
| 0° (baseline) | 0.663 | 0.642–0.676 | 50 |  |  |
| 5° | 0.540 | 0.513–0.563 | 50 |  |  |
| 10° | 0.188 | 0.092–0.254 | 50 |  |  |
| 15° | 0.000 | 0.000–0.000 | 50 |  |  |
| Division orientation range (SD of the division orientation) |  |  |  |  |  |
| 8° (baseline) | 0.663 | 0.642–0.676 | 50 |  |  |
| 24° | 0.602 | 0.567–0.625 | 50 |  |  |
| 41° | 0.556 | 0.517–0.586 | 50 |  |  |
| 57° | 0.433 | 0.341–0.494 | 50 |  |  |
| 74° | 0.220 | 0.150–0.385 | 50 |  |  |
| 90° | 0.085 | 0.000–0.205 | 50 |  |  |
| Differentiation rule, 50% offset (daughter that remains the NB) |  |  |  |  |  |
| Apical (WT rule) | 0.563 | 0.535–0.581 | 50 |  |  |
| Basal (inverted rule) | 0.557 | 0.531–0.572 | 50 |  |  |
| Random | 0.138 | 0.000–0.200 | 50 |  |  |
| Offset shift (division offset) |  |  |  |  |  |
| 93% (baseline) | 0.663 | 0.642–0.676 | 50 | 48 |  |
| 50% | 0.563 | 0.535–0.581 | 50 | 29 |  |
| 22% | 0.604 | 0.593–0.621 | 50 | 40 |  |
| 7% | 0.644 | 0.631–0.662 | 50 | 75 |  |
| Apical vs. basal NB identity: Mann–Whitney *U* test, *p* = 0.292 |  |  |  |  |  |
| **C. Lineages with more than one NB whose NBs are all connected, *mud* (Figure 7)** |  |  |  |  |  |
| Condition | Connected/total | % | 95% CI (%) | *p* vs. experiment<sup>a</sup> |  |
| Experiment | 29/34 | 85.3 | 68.9–95.0 | – |  |
| Experiment, incl. single-NB lineages (Figure S3) | 54/59 | 91.5 | – | – |  |
| Simulation, *J* = 60 |  |  |  |  |  |
| Reorientation 0° | 41/50 | 82.0 | 68.6–91.4 | 0.772 |  |
| Reorientation 30° | 28/50 | 56.0 | 41.3–70.0 | 0.008 |  |
| Reorientation 60° | 23/47 | 48.9 | 34.1–63.9 | 9.2 × 10<sup>-4</sup> |  |
| Simulation, *J* = 50 |  |  |  |  |  |
| Reorientation 0° | 44/50 | 88.0 | 75.7–95.5 | 0.751 |  |
| Reorientation 30° | 32/50 | 64.0 | 49.2–77.1 | 0.046 |  |
| Reorientation 60° | 27/47 | 57.4 | 42.2–71.7 | 0.008 |  |
| Simulation, *J* = 40 |  |  |  |  |  |
| Reorientation 0° | 44/50 | 88.0 | 75.7–95.5 | 0.751 |  |
| Reorientation 30° | 42/50 | 84.0 | 70.9–92.8 | 1.000 |  |
| Reorientation 60° | 39/47 | 83.0 | 69.2–92.4 | 1.000 |  |
| Simulation, *J* = 60, 50 and 40 pooled |  |  |  |  |  |
| Reorientation 30° | 102/150 | 68.0 | 59.9–75.4 | – |  |
| Reorientation 60° | 89/141 | 63.1 | 54.6–71.1 | – |  |
| **D. Pooled comparisons of NB connectivity, simulated *mud* (Figure 7)** |  |  |  |  |  |
| Comparison | First group | Second group | *p*<sup>a</sup> |  |  |
| *J* = 60, 50 and 40 pooled |  |  |  |  |  |
| No reorientation vs. any | 129/150, 86.0% (79.4–91.1) | 191/291, 65.6% (59.9–71.1) | 3.3 × 10<sup>-6</sup> |  |  |
| Reorientation 30° and 60° pooled |  |  |  |  |  |
| *J* = 60 vs. experiment | 51/97, 52.6% (42.2–62.8) | 29/34, 85.3% (68.9–95.0) | 9.0 × 10<sup>-4</sup> |  |  |
| *J* = 50 vs. experiment | 59/97, 60.8% (50.4–70.6) | 29/34, 85.3% (68.9–95.0) | 0.010 |  |  |
| *J* = 40 vs. experiment | 81/97, 83.5% (74.6–90.3) | 29/34, 85.3% (68.9–95.0) | 1.000 |  |  |
| *J* = 60 vs. *J* = 50 | 51/97, 52.6% (42.2–62.8) | 59/97, 60.8% (50.4–70.6) | 0.310 |  |  |
| *J* = 50 vs. *J* = 40 | 59/97, 60.8% (50.4–70.6) | 81/97, 83.5% (74.6–90.3) | 6.9 × 10<sup>-4</sup> |  |  |
| *J* = 60 vs. *J* = 40 | 51/97, 52.6% (42.2–62.8) | 81/97, 83.5% (74.6–90.3) | 6.0 × 10<sup>-6</sup> |  |  |
| **E. Trend in NB connectivity across** *J* = 60**, 50 and 40, simulated *mud* (Figure 7)** |  |  |  |  |  |
| Reorientation | *z* | *p*<sup>b</sup> |  |  |  |
| 0° | 0.86 | 0.387 |  |  |  |
| 30° | 3.00 | 0.003 |  |  |  |
| 60° | 3.42 | 6.3 × 10<sup>-4</sup> |  |  |  |
| 30° and 60° pooled | 4.54 | 5.8 × 10<sup>-6</sup> |  |  |  |
| **F. Symmetric NB divisions, simulated** |  |  |  |  |  |
| Condition | Symmetric/total | % | 95% CI (%) |  |  |
| *mud*, VCV=0, unregulated | 1,031/7,654 | 13.47 | 12.71–14.26 |  |  |
| *mud*, VCV=0, NB-contact regulation | 171/1,161 | 14.73 | 12.74–16.90 |  |  |
| *mud*, VCV=0, volume-based regulation | 842/6,123 | 13.75 | 12.90–14.64 |  |  |
| *mud*, VCV=1, unregulated | 9,888/71,840 | 13.76 | 13.51–14.02 |  |  |
| *mud*, VCV=1, NB-contact regulation | 661/4,804 | 13.76 | 12.80–14.77 |  |  |
| *mud*, VCV=1, volume-based regulation | 104/879 | 11.83 | 9.77–14.15 |  |  |
| WT with the *mud* offset and fate rules, VCV=1, unregulated | 0/1,327 | 0.00 | 0.00–0.28 |  |  |

<sup>a</sup>Fisher's exact test. <sup>b</sup>Cochran–Armitage test for trend.

## Notes

https://zenodo.org/records/25533720

https://github.com/bagherilab/ARCADE

https://zenodo.org/records/25342883

### Competing Interest Statement

The authors have declared no competing interest.

