## Supplementary material for "A calibrated Cellular Potts Model identifies how rules governing division geometry and size-dependent growth impact *Drosophila* neuroblast lineage morphology": Key Resources Table

| REAGENT or RESOURCE | SOURCE | IDENTIFIER |
| --- | --- | --- |
| **Antibodies** | | |
| Rat monoclonal anti-Deadpan (clone 11D1BC7) | Abcam | Cat# ab195173; RRID: AB_2687586 |
| Mouse anti-Prospero | Gift from Chris Doe | N/A |
| Goat anti-rat IgG (H+L), Alexa Fluor 647 | Thermo Fisher Scientific (Invitrogen) | Cat# A-21247; RRID: AB_141778 |
| Goat anti-mouse IgG (H+L), Alexa Fluor 405 | Thermo Fisher Scientific (Invitrogen) | Cat# A-31553; RRID: AB_221604 |
| **Chemicals, peptides, and recombinant proteins** | | |
| Schneider’s Insect Medium | Sigma-Aldrich | Cat# S0146 |
| HyClone Bovine Growth Serum | Cytiva | Cat# SH30541.03 |
| **Deposited data** | | |
| Simulation output and segmented experimental lineage images | This paper | Zenodo: https://doi.org/10.5281/zenodo.25342883 |
| **Experimental models: Organisms/strains** | | |
| *D. melanogaster*: $mud^4$ | Prokop and Technau, 1994 | FlyBase: FBal0012574 |
| *D. melanogaster*: *asense-Gal4* (chromosome 2) | San-Juán and Baonza, 2011 | FlyBase: FBtp0071337 |
| *D. melanogaster*: *pUAST-mCherry-Jupiter*/*TM6* | Cabernard and Doe, 2009 | FlyBase: FBtp0040573 |
| **Software and algorithms** | | |
| ARCADE (agent-based modeling framework, cellular Potts model), commit 8035a1f2 | Yu and Bagheri, 2021 | https://github.com/bagherilab/ARCADE |
| Simulation setup, analysis, and figure code (neuroblast-lineage-cpm-analysis v1.0.0) | This paper | https://github.com/bagherilab/neuroblast-lineage-cpm-analysis; Zenodo: 10.5281/zenodo.25533730 |
| Imaris 9.6 | Oxford Instruments | RRID: SCR_007370 |
| OpenJDK 21 | Oracle | https://openjdk.org |
| Python 3.14 | Python Software Foundation | RRID: SCR_008394 |
| NumPy 2.4.4 | Harris et al., 2020 | RRID: SCR_008633 |
| SciPy 1.17.1 | Virtanen et al., 2020 | RRID: SCR_008058 |
| pandas 3.0.2 | McKinney, 2010 | RRID: SCR_018214 |
| Matplotlib 3.10.8 | Hunter, 2007 | RRID: SCR_008624 |
| NetworkX 3.6.1 | Hagberg et al., 2008 | RRID: SCR_016864 |
| trimesh 4.11.5 | Dawson-Haggerty et al. | https://github.com/mikedh/trimesh |
| Shapely 2.1.2 | Gillies et al. | https://github.com/shapely/shapely |
| Rtree 1.4.1 | Rtree contributors | https://github.com/Toblerity/rtree |
| Inkscape 1.4.4 | Inkscape Project | RRID: SCR_014479 |
